# Predictive anchoring explains stable and heterogeneous predictive coding in grid cells

**DOI:** 10.64898/2026.12.03.771061

**Authors:** Wolf De Wulf, Amir Dori, Chris Halcrow, Matthias H. Hennig, Matthew F. Nolan

## Abstract

How does the brain represent not only where an animal is, but where it is going? Grid cells provide a representation of space, yet their activity can also anticipate future locations. Whether this prediction is generated within grid networks or inherited from inputs is unclear. We combined analyses of recordings from mice and rats with computational modelling to distinguish these possibilities. A novel grid cell generalised linear model revealed an overall predictive bias, with stable differences in how far individual grid cells looked ahead, even within the same module. Our model comparisons identified predictive anchoring as a mechanism that explains both stable prediction and variance within modules. In this mechanism, spatial inputs that ordinarily help grid cells track current location instead guide them towards future locations. Consistent with this account, we find that neurons in candidate input populations carry predictive information, with the distance they look ahead clustered across locations in the environment. We propose that learned expectations about future locations described by successor representations explain the predictive content and spatial organisation of these inputs. Together, our findings suggest that grid cells inherit predictions from their inputs rather than generate them independently. This reframes spatial anchoring as a source of behaviour-dependent prediction, linking the brain’s representation of space to expectations about what comes next without requiring explicit planning.

## Introduction

Navigation requires more than tracking current location: anticipating where movement will lead can help guide upcoming actions. Neural representations of potential future locations could support this ability and have been reported across the hippocampal–entorhinal circuit (Bennett et al., 2026; Chaudhuri-Vayalambrone et al., 2023; Csordás et al., 2024; De Almeida et al., 2012; Ouchi & Fujisawa, 2024). Grid cells in the medial entorhinal cortex (MEC) occupy a key position in predictive theories of this circuit. They are proposed to supply a current location code from which hippocampal predictions are constructed (Stachenfeld et al., 2017), yet they can themselves represent future locations (Ouchi, 2026; Sinha et al., 2026). This raises the question of how grid cells generate prospective signals. Do they generate them internally, through the continuous-attractor dynamics that are thought to generate grid fields, or do they inherit them through predictive feedback from elsewhere in the circuit?

Recent work has explored possible mechanisms at different levels. HCN channel-dependent depolarisation of grid cells in continuous attractor models can advance spiking as inhibition declines on field entry, producing a small prospective bias that is enhanced by asymmetric inhibitory connectivity (Shaikh & Assisi, 2025). In learning-based models, prospective coding can emerge as feedforward connectivity self-organises through Hebbian plasticity, firing-rate adaptation, and global inhibition (Emina & Kropff, 2026). In these models, adaptation shifts population activity ahead of a moving input, with successive feedforward layers amplifying this effect (Emina & Kropff, 2026). The extent to which these or other models account for the statistics of predictive grid coding in experimental data is largely unclear.

How predictive grid codes relate to other nonlocal spatial representations, including phase precession (O’Keefe & Recce, 1993) and left–right alternating theta sweeps (Vollan et al., 2025), also remains unclear. Theta sweeps can be biased towards goals or locations of interest (Tang et al., 2026; Vollan et al., 2026; Yu et al., 2026), suggesting that grid representations beyond the animal’s current position might reflect plans oriented towards future locations. However, predictive grid cells can also emerge in artificial networks trained to perform path integration without an explicit predictive or planning objective (Sinha et al., 2026). This suggests that predictive grid activity could arise from mechanisms that extrapolate ongoing movement, while providing information that other brain areas could use for planning.

Here, we evaluate mechanisms of predictive grid coding by comparing model predictions to experimental data from mice and rats. Using a novel grid cell generalised linear model (GLM) that estimates predictive shifts more accurately than existing methods, we identify stable predictive coding in both species. Because we find that cells within the same grid module exhibited different preferred shifts, the population level statistics of predictive coding are hard to explain with standard models of grid cell dynamics. We propose a mechanism, predictive anchoring, in which inputs from other neurons pull grid activity towards representations of future locations. This mechanism can explain both stable predictive coding and differences between cells. We identify neurons in the hippocampus and entorhinal cortex whose activity is consistent with the required predictive inputs, and use simulations to explore how such inputs could arise from learned expectations about future locations. Together, our findings suggest that spatial inputs that anchor the brain’s map to the animal’s current position may also help anticipate where the animal will go next.

## Results

### A novel grid cell GLM accurately extracts travel shift distributions

We evaluated predictive grid representations in publicly available MEC recordings made from mice and rats during free foraging (see Table 1). When we used a previously proposed method to identify predictive grid activity, based on finding the travel shift along an animal’s trajectory that maximises each neuron’s grid score (Chaudhuri-Vayalambrone et al., 2023; Ouchi & Fujisawa, 2024), the resulting distributions were broad and heavy-tailed (Supp. Figure 1). This raises questions about the accuracy of the shift estimates obtained with this approach. Grid scores measure hexagonal symmetry in spatial autocorrelograms (Barry & Burgess, 2017), so maximising them may select the shift that makes the spatial firing pattern most grid-like, rather than the shift that best predicts when the cell fires. As an alternative, we developed a grid cell generalised linear model (GLM) that evaluates shifts by how well a hexagonal spatial model predicts held-out firing activity. For each candidate shift, we fit a Poisson GLM with a hexagonal Gaussian lattice basis (see Methods, Figure 1A). Cells were classified as grid cells if the model accurately predicts held-out activity and the preferred shift is stable. We compared both methods in simulations with known travel shifts, and at different noise levels.

**Figure 1:**
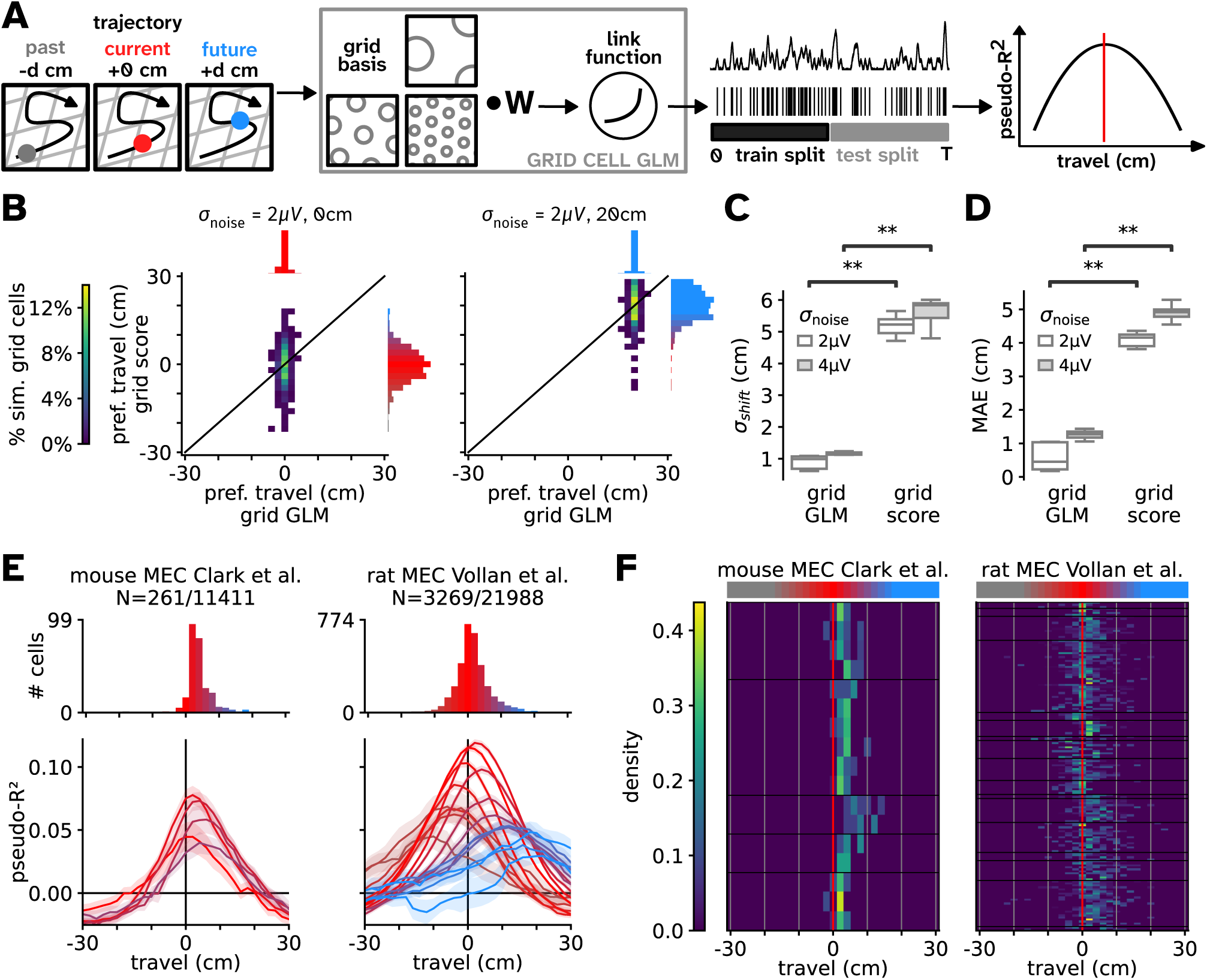
A grid cell GLM reveals accurate, heterogeneous preferred travel distributions in MEC recordings from mice and rats. **(A)** We consider past (gray), current (red), and future (blue) locations along foraging trajectories in a 2D environment. We developed a novel grid cell GLM that uses grid cell basis functions to predict the activity of grid cells given 2D location. We split sessions into halves, training the GLM on the first, and evaluating it on the second. We fit one grid cell GLM per travel shift and report the pseudo-R^2^. Cells whose maximal pseudo-R^2^ is positive and significantly higher than a mean activity model are considered grid cells. **(B)** Extracted preferred travel shift for the grid score vs. grid cell GLM, at different noise levels (*σ*_noise_) and imposed travel shifts. **(C)** Standard deviation of the extracted shift distribution of grid cell GLM versus grid score for simulations with imposed shifts ranging from −20 to 20cm, at 5cm increments and *σ*_noise_ = 2*μV* (one-sided Wilcoxon signed-rank test, *σ*_shift_: *σ*_noise_ = 2*μV*: GLM=0.880 vs. score=5.201, p=0.00195; *σ*_noise_ = 4*μV*: GLM=1.180 vs. score=5.640, p=0.00195). **(D)** Same as (C) for mean absolute error (MAE) to the imposed shift (one-sided Wilcoxon signed-rank test, MAE: *σ*_noise_ = 2*μV*: GLM=0.606 vs. score=4.090, p=0.00195; *σ*_noise_ = 4*μV*: GLM=1.230 vs. score=4.870, p=0.00195). **(E)** For 1 mouse and 1 rat dataset with MEC cells (see Methods for dataset references), classified using grid cell GLMs; top row: number of cells per preferred travel shift, colour-coded from past (gray), to current (red), to future (blue); bottom row: pseudo-R^2^ across travel shifts, grouped by preferred travel shift. Line indicates mean, shade indicates standard error. **(F)** Preferred travel shift distributions per grid cell module. Travel colour scheme is given at the top. Heatmap colour indicates density, blocks indicate animals, and every row indicates a module.

In simulated data, grid scores and the grid cell GLM identified the same grid cells, but grid scores yielded broader preferred shift distributions (one-sided Wilcoxon signed-rank test, *σ*_shift_: *σ*_noise_ = 2*μV*: GLM=0.880 vs. score=5.201, p=0.00195; *σ*_noise_ = 4*μV*: GLM=1.180 vs. score=5.640, p=0.00195, Figure 1B-C) and larger errors relative to imposed shifts (one-sided Wilcoxon signed-rank test, MAE: *σ*_noise_ = 2*μV*: GLM=0.606 vs. score=4.090, p=0.00195; *σ*_noise_ = 4*μV*: GLM=1.230 vs. score=4.870, p=0.00195, Figure 1D). The GLM’s accuracy advantage persisted at higher noise levels (Supp. Figure 2), and it also yielded narrower shift distributions in MEC recordings (Figure 1E). These results show that grid structure alone does not sufficiently constrain travel shift estimates. In contrast, the GLM needs to predict held-out firing activity, ruling out shifts that only improve grid structure, but not prediction performance. Therefore, we used the GLM for all subsequent preferred travel shift analyses.

### Grid cells exhibit heterogeneous travel shifts within single modules

To constrain potential mechanisms of predictive grid coding, we need to characterise not only strongly predictive grid cells but the full distribution of preferred shifts across the grid cell population. Previous studies have either examined relatively small populations or focused on strongly predictive cells only, leaving the extent and organisation of predictive shifts unclear. This is important to address, as whether cells within a single grid module share a common predictive shift or exhibit different preferred shifts places distinct constraints on potential mechanisms.

Across 3647 grid cells from 45 animals, the 5th–95th percentiles of GLM-derived preferred shifts were 0 to 10cm in mice and −6 to 10cm in rats. A Bayesian mixed-effects analysis (see Methods) estimated positive mean shifts in both mice (3.29cm, 95% highest-density credible interval [2.33, 4.32]cm) and rats (1.46cm [0.57, 2.27]cm). Rats had a smaller mean shift (rat–mouse difference: −1.84cm [−3.18, −0.54]cm) but greater variability around animal-specific means (rat-to-mouse residual variance ratio: 2.01 [1.66, 2.34]). Crucially, this variability occurred predominantly within individual grid modules. A mixed-effects analysis of 2923 grid cells from 181 modules across 38 sessions and 22 animals attributed 84.0% of within-session shift variance to differences within modules and only 16.0% to differences between module means (see Methods, Figure 1F, Supp. Figure 3). These differences were also stable. Beyond the within-session GLM stability requirement, independently estimated shifts in the same cells were correlated across two foraging sessions separated by an hour (Supp. Figure 4). Preferred shifts further showed no clear relationship with grid scale, orientation, size, or phase coordinate (Supp. Figure 5). Time and travel shifts were highly correlated, with no significant difference in GLM performance (Supp. Figure 6), consistent with independent datasets (Chaudhuri-Vayalambrone et al., 2023; Ouchi & Fujisawa, 2024; Sinha et al., 2026).

In summary, both mouse and rat MEC contains not only predictive grid cells, but a broad distribution of preferred shifts, from current to distant future positions. Both species show a slight overall bias towards future positions, and most of the variation occurs within the same grid module. These findings pose two constraints for models aiming to account for predictive grid firing. First, they must explain a global predictive offset, and second they should also allow variance in preferred shifts within one module.

### Standard attractor dynamics, predictive velocity, and precessing anchoring inputs do not fully explain predictive grid coding

Can standard grid cell attractor dynamics generate the observed shifts? We tested a spiking excitatory–inhibitory model (Pastoll et al., 2013) in which velocity inputs move attractor activity and place cell anchoring corrects positional drift (see Methods, Supp. Figure 7A). Using real trajectories and the GLM analysis, we found that strong anchoring produced tight current-position coding, and weaker anchoring did not yield predictive shifts (Supp. Figure 7B).

We next asked whether predictive velocity inputs could move grid activity ahead of the animal. By supplying the attractor with future-shifted velocity signals while keeping anchoring inputs unchanged (Supp. Figure 11A), we were able to impose stable predictive grid activity (Supp. Figure 11B). However, extending the GLM framework to speed and head direction cells in the MEC recordings showed that predictive velocity information is not available (Supp. Figure 11).

Another possibility we tested made use of theta modulation, selectively gating information from phase-precessing anchoring cells to the phase at which they represent future locations (Supp. Figure 12A). This mechanism produced slightly predictive grid activity, but predicted a relationship between preferred theta phase and preferred travel shift (Supp. Figure 12F) that we did not find in the mouse or rat recordings (Supp. Figure 12G-H).

Together, these tests show that prediction does not arise automatically from the standard attractor model. Predictive velocity and phase-precessing inputs work in simulations, but require signals or predict relationships that were not evident in the analysed recordings.

### Miscalibrated velocity gain explains slightly predictive offsets

Could errors in velocity gain generate predictive shifts? If velocity inputs move activity through the attractor faster than the animal moves, the represented position could be ahead of the animal, while anchoring inputs limit the accumulated error (Figure 2A). Simulations with varying velocity gains produced consistent predictive shifts of up to 4cm (Figure 2B-C). At higher gains, however, activity moved too far from the anchoring input and the network lost its grid-shaped spatial firing (Figure 2D). This reflects an inherent trade-off in the model. Prediction requires displacement from the anchoring input, but excessive displacement disrupts grid activity. Varying anchoring strength did not overcome this limit (Supp. Figure 8).

**Figure 2:**
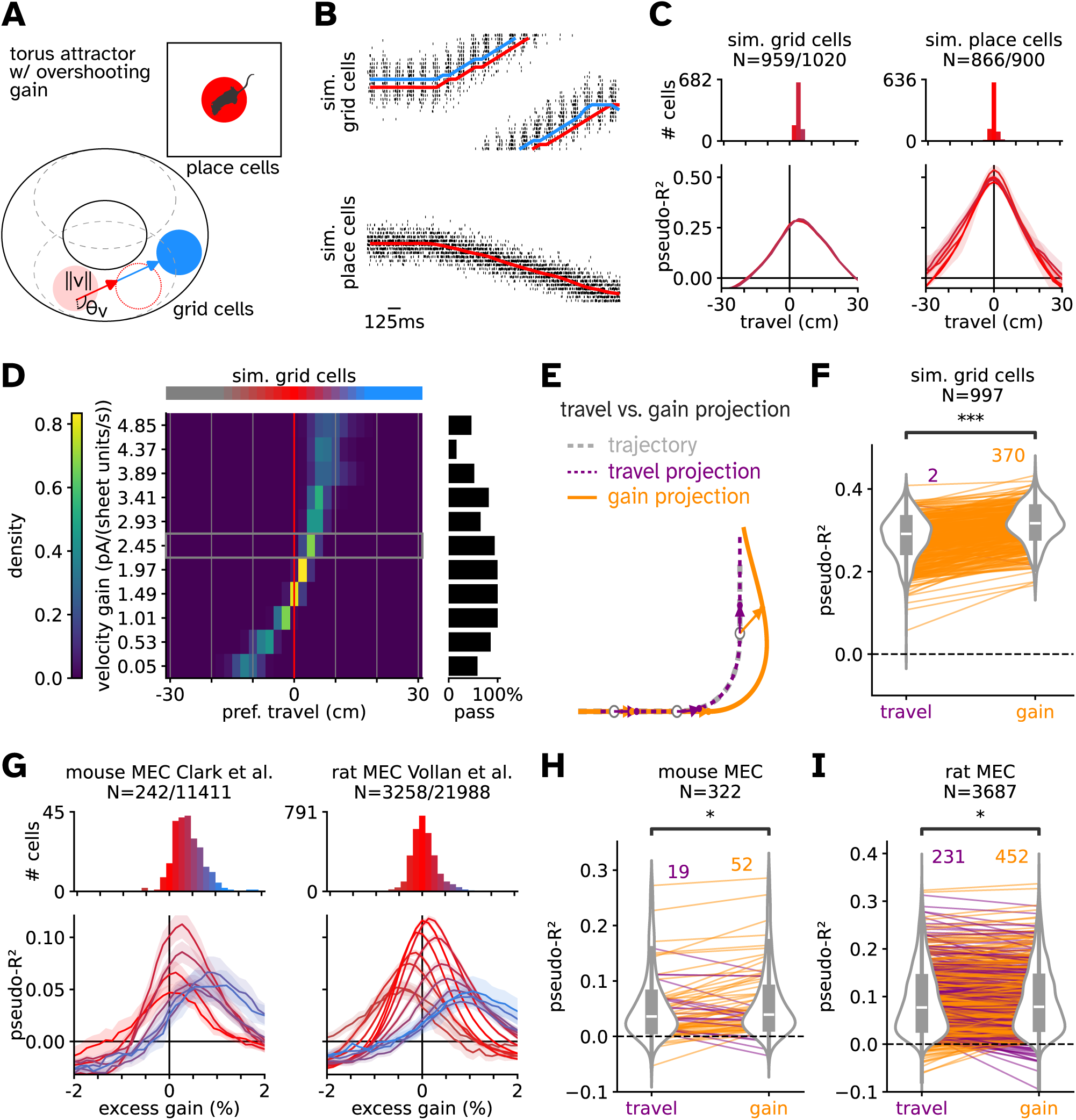
Miscalibrated velocity gain explains slightly predictive grid cell offsets. **(A)** We simulate a spiking torus attractor with anchoring place cell input and and varying velocity gains. **(B)** Spike raster for a segment of 2 seconds of simulated data. The red line indicates the cell whose firing field centre is closest to the current position, the blue line indicates the same but for position 5cm in the future. **(C)** Top row: number of cells per preferred travel shift, colour-coded from past (gray), to current (red), to future (blue). Bottom row: pseudo-R2 across travel shifts, grouped by preferred travel shift. Line indicates mean, shade indicates standard error. Left column: for simulated grid cells, fitted with a grid cell GLM. Right column: for simulated place cells, using a spatial GLM. **(D)** Density of simulated grid cell preferred travel shifts versus velocity gain. Top: past-current-future colour mapping. Right: percentage of cells that pass the grid GLM criterium. The highlighted row is the simulation in (C). **(E)** Travel projections (purple) always stay on the original trajectory (gray), but offset at a fixed distance. Gain projections (orange) accumulate overshooting (or undershooting) gain, potentially going off trajectory. A temporal correction pulls the projection back to the trajectory (simulating anchoring input). **(F)** Pseudo-R2 for simulated grid cells when grid cell GLMs are fit using travel (purple) vs. gain (orange) projections. Coloured lines (and matching counts) indicate cells whose performance is significantly higher in one projection (one-sided Wilcoxon signed-rank test). Population test is applied on median pseudo-R2 scores per cell (one-sided Wilcoxon signed-rank test: *p* < 1*e*^−6^). **(G)** Same as (C) but for mouse and rat MEC cells and using gain projections. **(H)** Same as (F) for mouse MEC cells and (linear mixed-effects model, 7 mice, gain−travel=0.609% points, 95% CI [0.0517, 1.17], p=0.0322). **(I)** Same as (H) for rat MEC cells (17 rats, gain−travel=0.159% points, 95% CI [0.0353, 0.283], p=0.0118).

To test whether an overshooting gain can nonetheless explain offsets in the data, we designed a gain projection (see Methods, Figure 2E). Unlike the travel projection’s fixed on-trajectory shift, it accumulates excess velocity input while gradually correcting towards the animal’s position. The resulting offset depends on the animal’s recent movement. In simulated grid cells, gain projections yielded higher GLM pseudo-R^2^ overall (two-sided Wilcoxon signed-rank test: *p* < 10^−6^), with significant improvements in a subset of individual cells (one-sided Wilcoxon signed-rank test, Figure 2F). Applied to mouse and rat recordings (Figure 2G), gain projections likewise improved population-level performance (linear mixed-effects model with animal-specific random intercepts; 7 mice, gain−travel=0.609% points, 95% CI [0.0517, 1.17], p=0.0322 17 rats, gain−travel=0.159% points, 95% CI [0.0353, 0.283], p=0.0118) and scores in subsets of cells (Figure 2H-I).

Thus, the simulations show that miscalibrated velocity gain can contribute to slight predictive shifts, and this is reflected in the data where gain-based projections better capture the firing of some grid cells. However, other cells were better described by travel projections, suggesting that a gain mismatch cannot fully account for predictive coding across the population. Moreover, in simulations, overshooting gain is limited to shifts of a couple of centimetres, leaving larger predictive shifts unexplained.

### Predictive anchoring input pulls the attractor towards future locations

Anchoring inputs are usually assumed to correct path-integration error by pulling grid activity towards the animal’s current location (Burak & Fiete, 2009). If these inputs instead represent future locations, they could provide a stable predictive signal that biases the grid attractor towards the future. We tested this by shifting anchoring place cell activity towards future locations along the animal’s trajectory while keeping velocity inputs unchanged (Figure 3A). Simulated grid cells closely followed these shifts (Figure 3B-C), but unshifted velocity inputs made them slightly smaller than the anchoring shifts (Figure 3D-E). Varying the anchoring connection strength controlled the balance (Supp. Figure 9A-B). Predictive anchoring did not extend the predictive range of a model with overshooting velocity gain (Supp. Figure 9C), consistent with gain-induced offsets diverging from the animal’s actual future trajectory.

**Figure 3:**
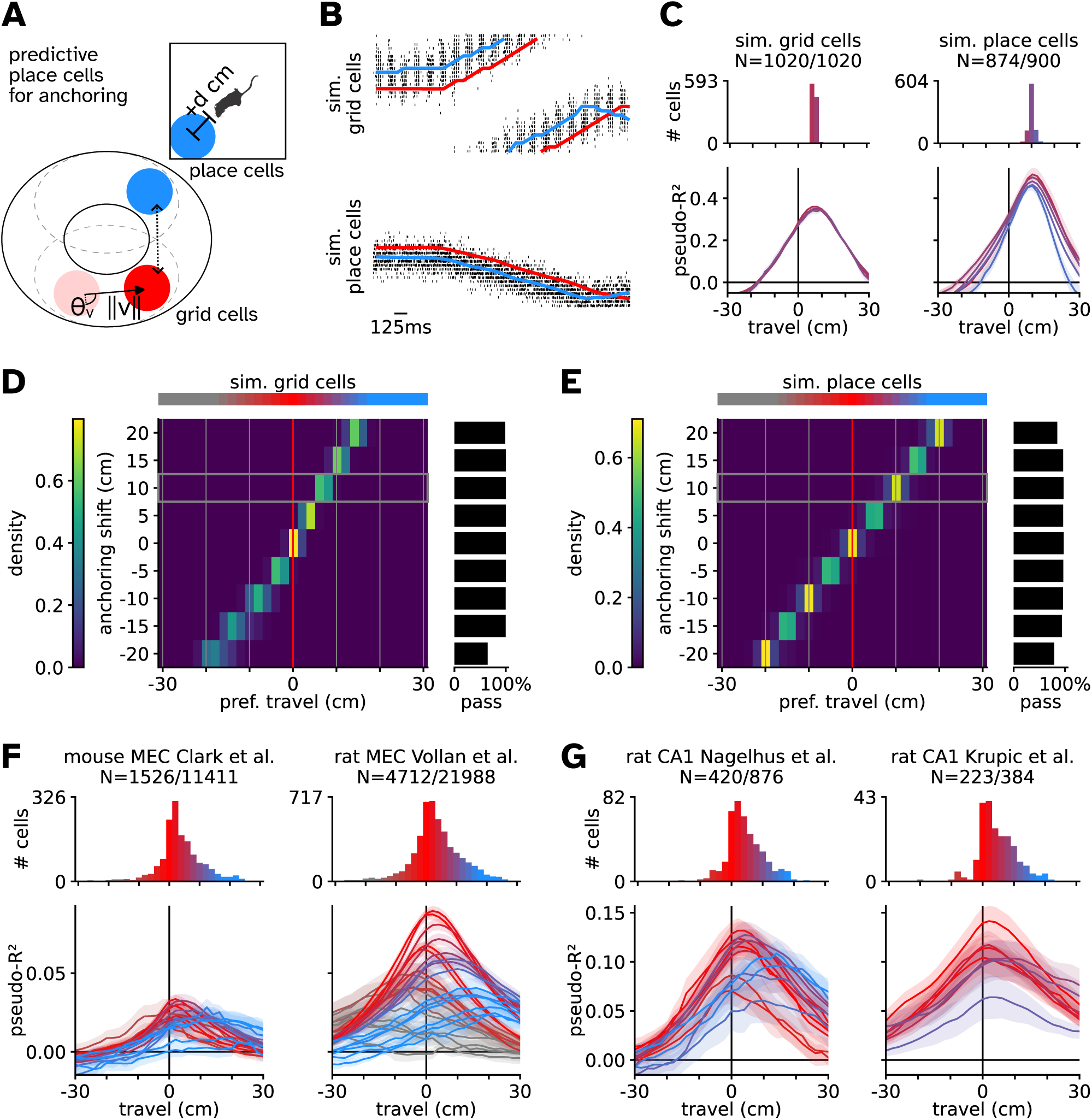
Predictive anchoring input can pull the grid cell attractor towards distant future locations. **(A)** We replace anchoring place cells in a grid cell attractor with predictive place cells. **(B)** Spike raster for a segment of 2 seconds of simulated data. The red line indicates the cell whose firing field centre is closest to the current position, the blue line indicates the same but for position 10 in the future. **(C)** Top row: number of cells per preferred travel shift, colour-coded from past (gray), to current (red), to future (blue). Bottom row: pseudo-R^2^ across travel shifts, grouped by preferred travel shift. Line indicates mean, shade indicates standard error. Left column: for simulated grid cells, fitted with a grid cell GLM. Right column: for simulated place cells, using a spatial GLM. **(D)** Density of simulated grid cell preferred travel shifts versus anchoring shift. Top: past-current-future colour mapping. Right: percentage of cells that pass the grid GLM criterium. The highlighted row is the simulation in (C). **(E)** Same as (D) but for simulated place cells. **(F)** For 2 datasets recorded from mouse and rat MEC, classified using spatial GLMs, grid cells excluded; top row: number of cells per preferred travel shift, colour-coded from past (gray), to current (red), to future (blue); bottom row: pseudo-R^2^ across travel shifts, grouped by preferred travel shift. Line indicates mean, shade indicates standard error. **(G)** Same as (F) but for 2 datasets recorded from rat CA1.

Predictive anchoring requires upstream neuronal populations that represent future locations. Using spatial GLMs, we identified non-grid spatial cells and estimated their preferred travel shifts in MEC (Figure 3F) and CA1 (Figure 3G). Across 6666 MEC cells from 53 animals, mean shifts were positive in both mice (2.94cm, [1.88, 3.93]cm) and rats (2.66cm, [1.83, 3.44]cm), with no clear species difference (rat−mouse: −0.281cm, [−1.55, 1.02]cm), although rats showed slightly greater variability around animal-specific means (rat-to-mouse residual variance ratio: 1.16, [1.07, 1.25]). Comparing 643 CA1 cells from 9 rats with 5018 MEC cells from 24 rats (30 rats in total), mean shifts were positive in both regions but larger in CA1 (4.91cm, [3.61, 6.25]cm) than MEC (2.49cm, [1.62, 3.36]cm; CA1−MEC: 2.41cm, [0.843, 3.85]cm), whereas MEC showed greater variability (MEC-to-CA1 variance ratio: 1.93, [1.71, 2.15]). Separate mixed-effects models with animal and session random intercepts attributed nearly all within-animal variance to variation within sessions (mouse MEC: 99.0%; rat MEC: 99.0%; rat CA1: 97.3%), rather than differences between session means (Supp. Figure 10).

Together, the simulations show that predictive anchoring can shift grid activity towards future locations, while experimental recordings identify non-grid spatial cells in CA1 and MEC that could provide such inputs. Both populations showed broad distributions of shifts within individual sessions, suggesting that heterogeneous predictive inputs shape a heterogeneous grid code.

### Spatial structure in the anchoring shift distribution causes heterogeneous grid cell shift distributions

Predictive anchoring could thus pull the grid attractor to distant future locations, but it remains unexplained how grid cells within the same module can have different preferred shifts. Simulating multiple modules with different imposed anchoring shifts could reproduce the population distribution, but not the heterogeneity within modules. This presents an apparent paradox, as cells belonging to a coherent attractor appear to encode different predictive offsets. One possible explanation is that the attractor does represent only one location at a time, but it switches coherently between current and future positions. To test this idea, we simulated varied distributions of anchoring inputs and looked at the effect on the attractor.

We started by assigning anchoring place cells predictive shifts drawn from a Gaussian distribution (mean 5cm, standard deviation 5cm), mimicking the variability observed in putative anchoring cells (Figure 3F-G). These inputs anchored the attractor and shifted it towards future locations, but did not broaden the preferred shift distribution (Figure 4A). Because every grid cell receives input from various anchoring cells, whose shifts vary uniformly across space, the inputs average out, pulling the attractor towards the mean anchoring shift.

**Figure 4:**
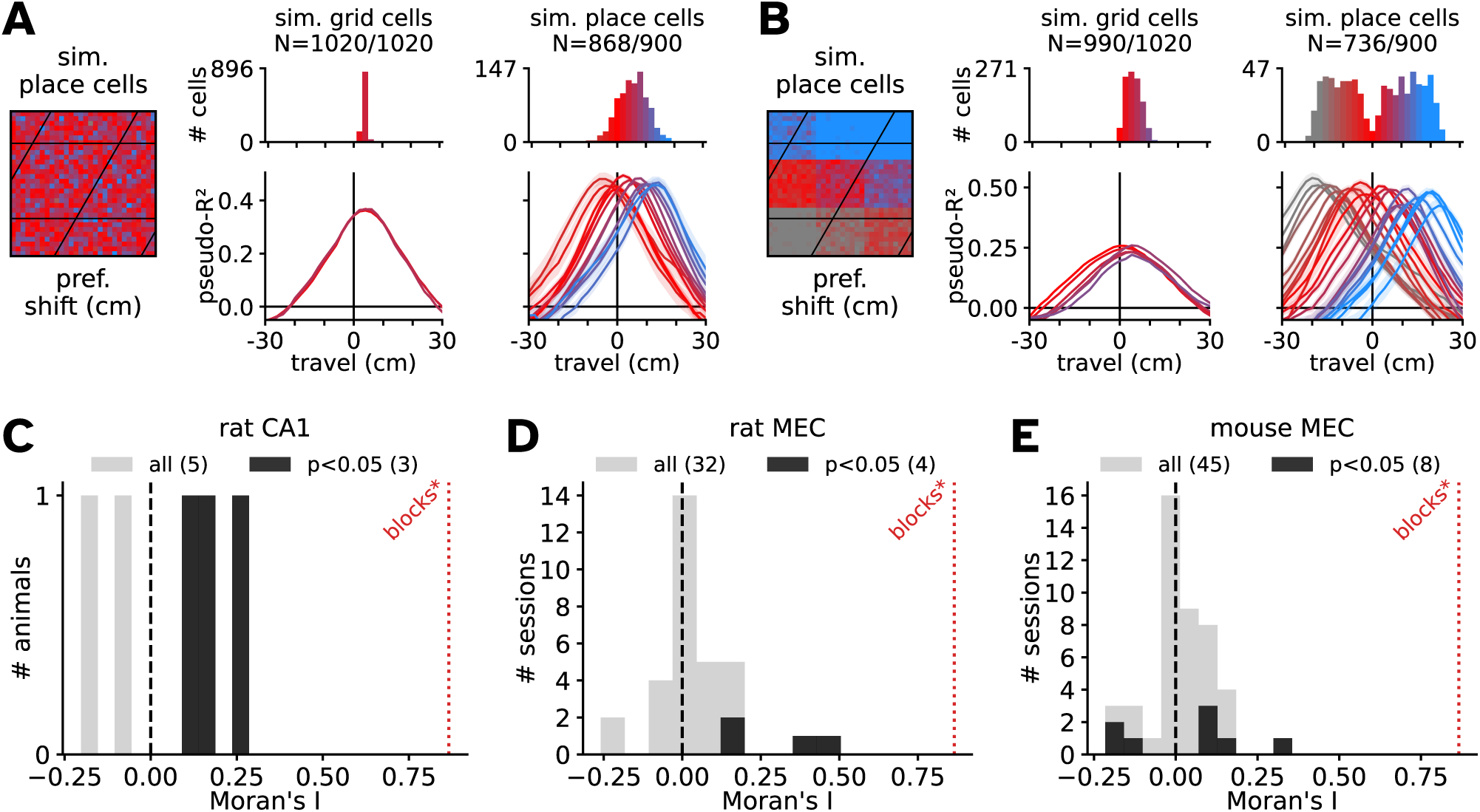
Spatial structure in the anchoring shift distribution explains heterogeneity in grid cell shift distributions. **(A)** Preferred travel shifts of simulated grid and place cells for a simulation where place cell preferred travel shifts came from a Gaussian distribution centred on 5cm, with a standard deviation of 5cm. Black lines indicate the torus anchoring in the environment. **(B)** Same as (A) for a simulation where place cells were assigned a preferred travel shift based on their preferred firing location in the environment. **(C)** Moran’s I quantifying the spatial clustering of firing field centre versus preferred travel shifts for rats with recordings in CA1. Red dashed lines indicate values for the simulations. **(D)** Same as (C) for rats with recordings in MEC. **(E)** Same as (C) for mice with recordings in MEC.

But what if the preferred shifts of the anchoring population were spatially correlated? If anchoring cells with nearby preferred firing locations also preferred similar shifts, different parts of the arena provide distinct anchoring signals, potentially allowing grid cells to express different shifts depending on where they fire. To test this idea, we introduced block structure in the anchoring population, assigning preferred shifts according to preferred firing location (Figure 4B). In this model, anchoring pulls the attractor towards future positions in some parts of the arena but not in others. This was reflected in the resulting shift distribution, which was now broader, and closer to that observed in the experimental data.

To assess whether the spatial organisation imposed in these simulations is also present in the recordings, we quantified spatial autocorrelation of preferred shifts in putative anchoring cells using Moran’s I, defining neighbours as cells with estimated firing field centres within 15cm of one another. Some animals and sessions showed significant spatial autocorrelation, indicating that nearby field centres were associated with similar preferred shifts more often than expected after shuffling shifts across cells (Figure 4C-E).

Together, the simulations show that spatially structured anchoring preferences can broaden the grid cell shift distribution within a single module. The spatial autocorrelation observed in some animals is consistent with structured preferences. Structured predictive anchoring thus offers a candidate explanation for both a population-level forward bias and heterogeneous preferred shifts within a module, without requiring separate attractors for each preferred shift.

### Successor-like anchoring can pull the attractor towards future locations

The preceding simulations impose spatially structured anchoring but do not explain how it develops. The successor representation offers a possible link to learning. By encoding expected future occupancy under a behavioural policy (Dayan, 1993), and because these expectations depend on location, behaviour, and environmental transitions, successor-like inputs could provide predictive and spatially structured anchoring shaped by experience. However, unlike predictive place cells, which represent position at a single future offset, successor-like activity combines predictions across a range of future times, with exponentially decreasing weight. This prediction is also defined in time rather than distance travelled, so the spatial extent of the predictive input therefore depends on the animal’s movement speed. For the same temporal horizon, faster movement extends the predictive input further, whereas slower movement concentrates it closer to the current position.

To test whether successor-like activity is nonetheless sufficient to explain the data, we simulated the attractor model with successor-like anchoring cells (see Methods, Figure 5A-C). These inputs could pull the attractor towards future locations, showing that predictive shifts can arise from temporally distributed anchoring rather than input representing a single future position. Exponential discounting, however, progressively weakens the anchoring input at longer horizons (Figure 5D-E), limiting the effective reach of successor-like anchoring.

**Figure 5:**
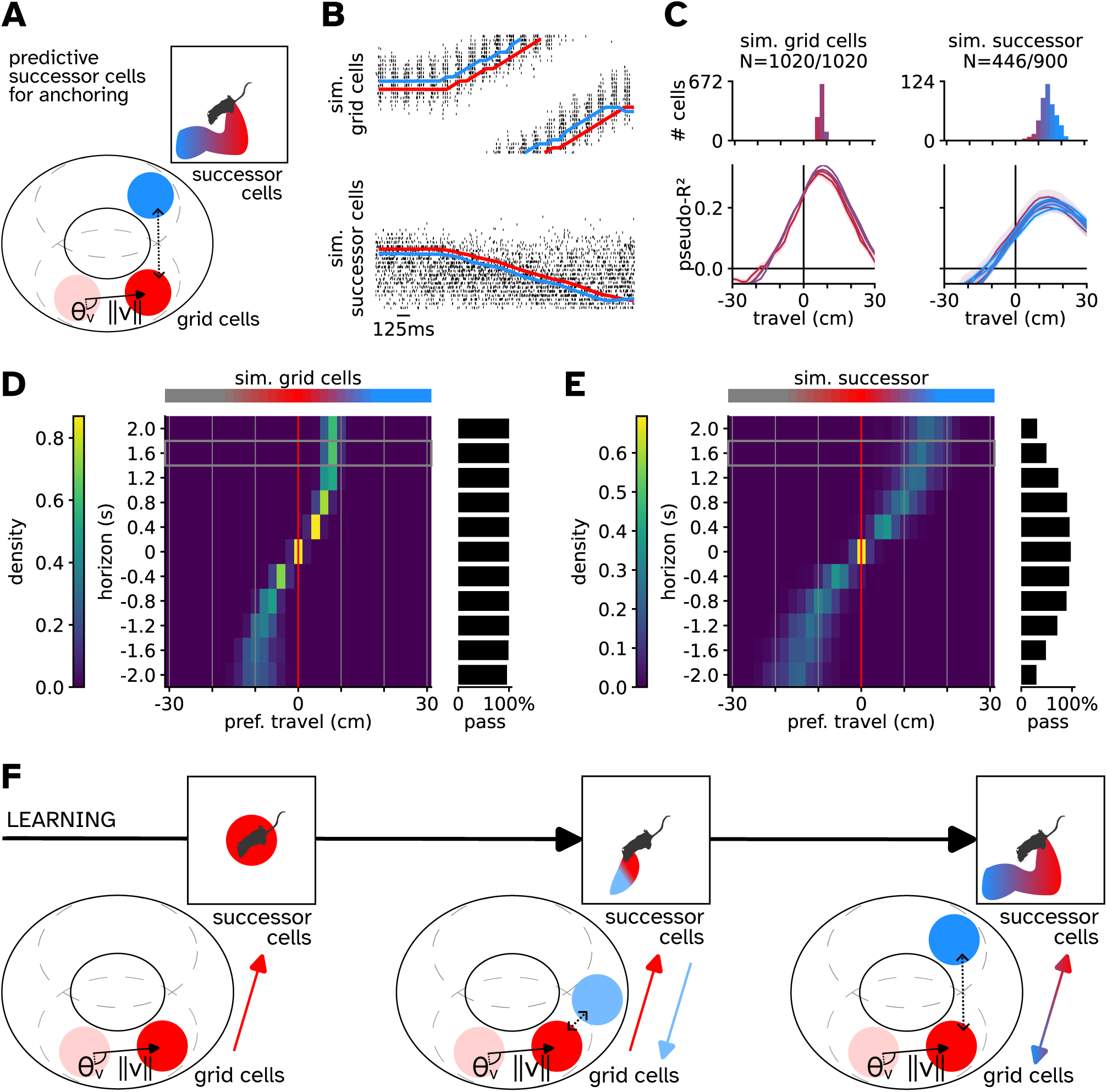
Successor-like anchoring can pull the attractor towards future locations. **(A)** We replace anchoring place cells in a grid cell attractor with predictive successor cells. **(B)** Spike raster for a segment of 2 seconds of simulated data. The red line indicates the cell whose firing field centre is closest to the current position, the blue line indicates the same but for position 5cm in the future. **(C)** Top row: number of cells per preferred travel shift, colour-coded from past (gray), to current (red), to future (blue). Bottom row: pseudo-R^2^ across travel shifts, grouped by preferred travel shift. Line indicates mean, shade indicates standard error. Left column: for simulated grid cells, fitted with a grid cell GLM. Right column: for simulated successor cells, using a spatial GLM. **(D)** Density of simulated grid cell preferred travel shifts versus successor time horizon. Top: past-current-future colour mapping. Right: percentage of cells that pass the grid GLM criterium. The highlighted row is the simulation in (C). **(E)** Same as (D) for simulated successor cells using spatial GLMs. **(F)** Predictive anchoring could be learnt as a successor representation that anchors grid cells at increasing distances.

## Discussion

We asked whether predictive grid coding could arise within a standard continuous-attractor network or instead requires predictive drive from elsewhere in the circuit. Using a novel grid cell GLM to analyse experimental data from mice and rats, we show that mechanistic models must explain stable predictive shifts and their variability within individual grid modules. We find that several candidate models are insufficient to fully explain both features in a way consistent with experimental observations, whereas models that employ predictive anchoring driven by upstream inputs can. Our analyses suggest that predictive anchoring may enable successor representations in hippocampal circuits to drive predictive grid firing.

Our model comparisons distinguish mechanisms that can generate a small predictive shift from those that can sustain more distant predictive coding. A standard grid cell attractor did not show predictive coding (Supp. Figure 7). Miscalibrated velocity gain produced predictive shifts of up to 4cm, but larger gain mismatches disrupted grid firing as attractor activity moved beyond the support of its anchoring inputs (Figure 2). Gain-based projections nonetheless better described some recorded cells, supporting velocity-gain miscalibration as a possible contributor to small predictive offsets. Predictive velocity inputs generated predictive grid shifts in simulations, but we found no evidence of predictive velocity information in the recorded MEC speed and head direction cells (Supp. Figure 11). Precessing anchoring inputs could generate slight predictive offsets, but predicted a relation between shift and preferred phase that was not found in experimental data (Supp. Figure 12). In contrast, predictive anchoring supported large stable shifts (Figure 3). Spatial structure in anchoring shifts further allowed grid cells within a single module to exhibit different shifts (Figure 4).

The successor representation, which describes expected future state occupancy under a behavioural policy (Dayan, 1993), offers a conceptual explanation for why anchoring inputs might possess both prediction and spatial structure. Successor representations have been proposed as an account of hippocampal activity (Stachenfeld et al., 2017), and recent work has proposed a more predictive representation in the subiculum (Bennett et al., 2026). Our model is compatible with hippocampal–subicular populations supplying such signals to the grid network, providing a predictive offset whose magnitude and direction vary across space, linking predictive drive and spatial heterogeneity within a single framework. Our successor-like simulations demonstrate that discounted future-occupancy inputs can support predictive grid activity but they do not establish that the recorded anchoring cells implement a successor representation (Figure 5). A biological successor representation could reflect learned expectations about future occupancy, rather than perfect knowledge of the animal’s future trajectory. Identifying such a representation from neural activity is challenging because the relevant internal states, behavioural policy, and discounting are unknown. The broader predictive anchoring mechanism does not depend on this specific implementation as other sources of spatially structured predictive input could produce similar effects.

The successor account offers a normative hypothesis for how both properties could arise from experience. If anchoring inputs acquire successor-like expectations through learning, predictive grid shifts should change as those expectations develop. In a novel environment, anchoring might initially favour current location, while repeated experience could then shift its influence towards anticipated locations (Figure 5F). Simultaneous recordings of candidate anchoring populations and grid cells could test whether changes in anchoring offsets accompany or precede changes in grid cell shifts. Goals, obstructions, and task demands offer further tests because they can alter expected future occupancy. Learning a detour or a goal-directed route should reshape predictive anchoring and, consequently, the grid cell shifts. More broadly, behaviour-dependent anchoring could contribute to grid distortions across environments (Krupic et al., 2015) or near rewards (Boccara et al., 2019; Butler et al., 2019).

Several limitations constrain the scope of our conclusions. While our simulations and analyses of experimental data support predictive anchoring as a mechanism that explains stable and heterogeneous grid cell prediction, they do not exclude contributions from additional mechanisms. For example, grid representations are sensitive to environmental geometry, local boundaries, and learned reward locations (Boccara et al., 2019; Butler et al., 2019; Krupic et al., 2015; Savelli et al., 2017), suggesting that their relationship to external inputs extends beyond correcting accumulated path-integration error. Moreover, we modelled individual grid modules and did not test how interactions between modules might alter their preferred shifts. Interactions between predictive populations could amplify or reshape these shifts (Emina & Kropff, 2026). We also modelled anchoring inputs without the reciprocal influence of grid activity on hippocampal representations. Such feedback may be important if grid signals help shape the representations from which predictive anchoring develops.

## Methods

We use [pynapple](https://pynapple.org/) for time-series analysis (Viejo et al., 2023). All our code is available on GitHub in the form of Python packages:

- [mecpy](https://github.com/wulfdewolf/mecpy) for the attractor simulations and figure generation.
- [pynts](https://github.com/wulfdewolf/pynts) for computing tuning scores and fitting GLMs.
- [loadi](https://github.com/chrishalcrow/loadi) as a wrapper to be able to query each dataset with the same interface.

### Datasets

All experimental data analysed in this article came from public datasets:

| **Region** | **Species** | **Reference** | **Link** |
|---|---|---|---|
| CA1 & MEC | rat | Chaudhuri-Vayalambrone et al. (2023) | https://figshare.com/articles/dataset/Data_for_Simultaneous_representation_of_multiple_time_horizons_by_entorhinal_grid_cells_and_CA1_place_cells_Cell_Reports/22794161/1?file=40506140 |
| CA1 | rat | Nagelhus et al. (2023) | https://search.kg.ebrains.eu/instances/0162668e-bef0-4754-8562-40440db5bc0c |
| MEC | rat | Vollan et al. (2025) | https://search.kg.ebrains.eu/instances/4080b78d-edc5-4ae4-8144-7f6de79930ea |
| MEC | mouse | Clark et al. (unpublished) | https://dandiarchive.org/dandiset/001854/draft |
| MEC | mouse | Mallory et al. (2021) | https://dandiarchive.org/dandiset/000053/0.210819.0345 |
| SUB | rat | Muessig et al. (2024) | https://rdr.ucl.ac.uk/articles/dataset/Subiculum_neuron_data_from_adult_and_developing_rats/24864732 |

### Grid score

To compute the grid score for a cluster we follow the procedures outlined by Barry & Burgess (2017). We start by computing a spatial tuning curve: binning spikes in 2.5cm spatial bins and dividing by the occupancy of that bin to get a rate in Hz, ignoring spikes and occupancy where the animal was moving slower than 3cm/s. We smooth the resultant tuning curve with a Gaussian filter with a standard deviation of 2 bins, keeping unvisited locations. We then compute the spatial autocorrelogram of the smoothed tuning curve, with corrections for edge effects and unvisited locations (see equation (1) of Barry & Burgess (2017)). In the resulting spatial autocorrelogram, we find the six peaks closest to the centre, excluding the centre peak itself. We use these peaks to define a ring with the inner edge being 0.5 times the mean distance to the 6 closest peaks, and the outer edge being 1.25 times that distance. The region of the autocorrelogram bounded by this ring is then rotated by increments of 30° up to 150°, and for each rotation we compute the Pearson correlation coefficient with the unrotated mask. The grid score is then defined as the difference between the lowest correlation with rotations of 60° and 120°, and the highest correlations of rotations with rotations of 30°, 90° and 150°.

We compute null distributions of grid scores per cluster by shifting spike times by a random number between 20*s* and the length of the session −20*s*. We do this 100 times per cluster and we combine the null distributions for an entire dataset and take the 95%-percentile as threshold for significance.

### Generalised Linear Models (GLMs)

We used a combination of the [NeMoS](https://nemos-neuro.org/en/latest/) (Balzani et al., 2026), scikit-learn (Pedregosa et al., 2011), and [scipy](https://scipy.org/) (Virtanen et al., 2020) Python packages to fit Poisson GLMs. We counted spikes in 50ms bins and interpolated behavioural variables to the bin centres. For angular variables, we interpolated sine and cosine components separately and recovered the angle using the arctangent. We restricted model fitting and evaluation to periods where speed exceeded 3cm/s.

#### Grid cell GLM

We represented spatial firing using a periodic sum of isotropic Gaussian fields centred on a triangular lattice. The lattice was defined by two vectors of length ℓ, separated by 60°, with orientation *θ*. Two phase parameters, *φ*_1_ and *φ*_2_, specified the lattice offset in lattice coordinates. All Gaussian components shared the same width and amplitude. For position ***x****_t_*, the expected spike count was

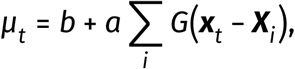

where ***X****_i_* are the lattice point centres, *b* is a positive background count, and *a* is a nonnegative amplitude shared across all fields. Each field used the same isotropic Gaussian,

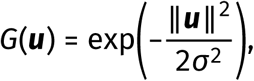

with a single shared standard deviation *σ* = *r*ℓ, where *r* is the width-to-spacing ratio. Unlike the spline GLMs, this model did not use a log-linear predictor. For each candidate lattice, we estimated background and amplitude by minimising the mean negative Poisson log-likelihood using L-BFGS-B. We did not regularise these parameters. We selected lattice spacing, orientation, width-to-spacing ratio, and phase by cross-validation. The initial spacing candidates ranged from 20% to less than 80% of the maximum spatial coordinate range, in 10cm steps. We initially tested six orientations evenly spaced over 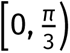, width-to-spacing ratios of 0.15 and 0.30, and phase values of 0, 1/3, and 2/3 along each lattice coordinate. After evaluating the initial parameter grid, we performed two rounds of local refinement around the two highest-scoring candidates. At each refinement level, we tested each parameter at its current value and at neighbouring values, using offsets equal to one-half and then one-quarter of the initial grid spacing. Phase values were wrapped modulo one, and spacing and width-to-spacing ratio were constrained to remain positive. We selected the highest-scoring candidate across all evaluated settings and refitted its background and amplitude using all training data.

#### Spline-based GLMs

The spline-based models used a log link, such that the expected spike count in bin *t* was

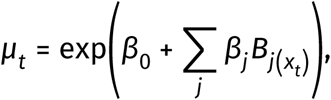

where *B_j_* denotes a basis function of the behavioural predictors *x_t_*. We fitted these models using PoissonRegressor with a Newton–Cholesky solver and L2 regularisation. Regularisation strengths were selected from *α* ∈ {10^−4^, 10^−3^, 10^−2^, 10^−1^}. Missing basis-feature values were replaced by feature-wise medians estimated from the training data within each fit.

#### Uniform spatial basis

We modelled spatial firing without imposing periodicity using a tensor product of uniformly spaced B-spline bases for the two position coordinates. For each coordinate, the number of basis functions was its bounded range divided by 5cm, rounded up.

#### Uniform speed basis

We used a one-dimensional B-spline basis for running speed. The number of basis functions was the bounded speed range divided by 2cm/s, rounded up.

#### Cyclic head direction basis

We used 60 cyclic B-spline basis functions for head direction.

#### Predictor bounds

Unless supplied explicitly, bounds were inferred from their finite observed values in the session. Position bounds were rounded outwards to multiples of 5cm, and speed bounds to multiples of 1cm/s. Angular predictors used a full angular domain, either [−*π*, *π*) or [0, 2*π*), according to the angular convention inferred from the observations. Linear predictor values outside their bounds were clipped, whereas angular values were wrapped into the specified domain.

#### Training, cross-validation, and held-out evaluation

We divided the available analysis epochs into approximately 20 intervals of equal duration. We used the first ten intervals for training and the remaining intervals for held-out evaluation. Within each interval, we retained only movement periods. We selected hyperparameters within the training data using two-fold cross-validation. Candidate models were ranked by their mean Poisson log-likelihood per bin, averaged across the two validation folds. Spline-model regularisation was selected using an exhaustive grid search, whereas Gaussian-grid parameters were selected using the coarse-to-fine search described above. After selection, each model was refitted using all training data. Held-out evaluation intervals were not used for hyperparameter selection. We evaluated the fitted model separately on each held-out interval. For each interval, we calculated McFadden’s Poisson pseudo-*R*^2^ (McFadden, 2021) as

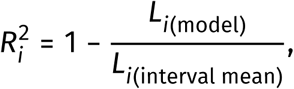

where *L_i_* denotes the mean Poisson log-likelihood per bin, including the log-factorial term. The baseline for this measure predicted the mean spike count of the evaluated interval. We summarised performance by the median of the finite interval-wise pseudo-*R*^2^ values. Separately, we compared model performance against a constant-rate null model whose expected spike count equalled the training-set mean. We compared the fitted model’s mean Poisson log-likelihood with that of this null model across held-out intervals using a one-sided Wilcoxon signed-rank test, testing whether the fitted model performed better. We excluded intervals with nonfinite scores and required at least three valid interval pairs.

#### Spatial properties of fitted models

For uniform spatial and grid models, we evaluated predicted firing on a regular spatial grid with 2.5cm spacing. We defined candidate firing fields as connected regions with predicted firing at least 50% of the global maximum. We retained only regions containing a local maximum that exceeded 90% of the global maximum. We counted these regions as firing fields. For uniform spatial GLMs, we converted each retained field’s area *A* to an equivalent circular diameter, 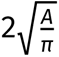, and reported the mean diameter across fields. For Gaussian-grid models, we instead reported the full width at half maximum of the fitted Gaussian components,

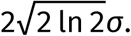

For uniform spatial GLMs, we also calculated the firing-weighted centre-of-mass using predictions on a spatial grid with 4cm spacing, retaining only spatial samples with predicted firing at least 50% of the global maximum.

### Behaviour shifts

Whenever we computed tuning scores or fitted models at behavioural shifts, we repeated the same fitting and evaluation procedure using shifted behavioural values. We retained the original timestamps and movement epochs wherever shifted data were available.

#### Time shifts

For a time shift of *t* seconds, we shifted behavioural values by *b* = *t* × sampling rate samples, truncating *b* towards zero to obtain an integer. We discarded samples for which shifted behavioural values were unavailable at the beginning or end of the recording.

#### Travel shifts

For a travel shift of *d* centimetres, we replaced each behavioural value with the value at a cumulative travelled distance *d* centimetres ahead of or behind its current sample. Before calculating travel shifts, we unwrapped angular variables, interpolated missing behavioural and trajectory values, and removed remaining samples with missing values. We computed cumulative distance from successive two-dimensional positions, or from the recorded travel variable in virtual-reality sessions. Behavioural values were then linearly interpolated at the shifted cumulative distances. Where multiple samples had the same cumulative distance, we used the last sample at that distance as the interpolation reference. Target distances outside the recorded trajectory were clipped to its endpoints. For a zero travel shift, we retained the processed, unshifted behavioural samples.

#### Gain projections

We projected two-dimensional position by accumulating an offset driven by movement velocity. We estimated velocity from the displacement between the current sample and the latest sample at or before 0.1s earlier, divided by their actual time separation. Near the start of the recording, we used the first available sample as the reference. Estimated velocities with magnitude at most 3cm/s were set to zero. The projected position was

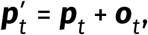

where ***p****_t_* was the recorded position and ***o****_t_* was an offset initialised to zero. For excess gain *g* and correction time constant *τ*, we updated the offset as

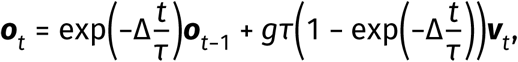

where Δ*t* was the time since the preceding sample and ***v****_t_* was the estimated velocity. This update accumulated a gain-dependent displacement while exponentially relaxing the offset towards zero. We used a correction time constant of 1s. Positive excess gain accumulated offsets in the direction of movement, whereas negative excess gain accumulated offsets in the opposite direction. An excess gain of zero left positions unchanged. Projected values retained the original timestamps and were subsequently subject to the predictor bounds.

For each neuron, we corrected the significance-test p-values across all tested shifts using Benjamini & Hochberg’s (1995) method. This correction treated the shifts within each analysis as one family of tests and yielded false-discovery-rate-adjusted p-values.

### Linear-mixed effects models

#### Global shift models

We analysed cell-level preferred shifts using Bayesian linear mixed-effects models fitted using [PyMC](https://www.pymc.io/index.html) (Abril-Pla et al., 2023). Only cells passing the relevant significance and exclusion criteria were included. For comparisons between species, species was included as a fixed effect, animal as a random intercept, and residual variance was estimated separately for each species. Species was coded as −0.5 for mice and +0.5 for rats, so that the intercept represented the equal-weight average of the species means and the species coefficient represented the rat–mouse difference. For regional comparisons of non-grid spatial cells, we restricted the analysis to rats and replaced species with region, coded as −0.5 for CA1 and +0.5 for MEC, with region-specific residual variances. Animal random intercepts were shared across regions when an animal contributed recordings from both. Animal offsets followed a zero-mean Gaussian distribution with a shared standard deviation within each model. We assigned zero-mean Gaussian priors to the intercept and species or region coefficient, with standard deviation twice the observed shift standard deviation. Animal and residual standard deviations received half-normal priors with scale equal to the observed shift standard deviation. We sampled four chains, each with 2000 tuning and 2000 retained iterations, using a target acceptance probability of 0.95. We summarised posterior means and 95% highest-density intervals for population mean shifts, species or region contrasts, and residual variance ratios.

#### Variance decomposition models

To partition preferred-shift variability across hierarchical levels, we fitted Gaussian linear mixed-effects models by restricted maximum likelihood using [statsmodels](https://www.statsmodels.org/stable/index.html) (Seabold & Perktold, 2010). For grid cells, the analysis included significant cells assigned to modules. The model included species as a fixed effect and random intercepts for animals, sessions within animals, and modules within sessions, with variance components shared across species. For non-grid spatial cells, we fit separate models for mouse MEC, rat MEC, and rat CA1, each with a fixed intercept and random intercepts for animals and sessions within animals. Random effects were assumed independent. Residual variance represented cell-to-cell variability within the finest grouping level, including uncertainty in estimated preferred shifts. We expressed each variance component as a fraction of their sum, excluding variation explained by fixed effects. For grid cells, within-module fraction of within-session variance was calculated as residual variance divided by the sum of module and residual variances. For non-grid spatial cells, within-session fraction of within-animal variance was calculated as residual variance divided by the sum of session and residual variances.

### Grid module clustering

Grid cells were clustered separately within each session through a custom procedure implemented with [scipy](https://scipy.org/) (Virtanen et al., 2020). Candidate modules contained at least nine cells, with a spacing *l* range ≤10 cm and a circular orientation *θ* range ≤6° (modulo 60°). A mixed-integer linear program selected non-overlapping candidate modules, first maximising the number of assigned cells and then minimising the number of modules. Unassigned cells were left unclassified. Optimality was guaranteed within the generated candidate modules.

### Spatial shift clustering

We quantified spatial autocorrelation of preferred shifts using Moran’s I. Cells with significant shift estimates were grouped by subject (for tetrode recordings from rat CA1) or session (for Neuropixels recordings). Groups required at least 20 cells and nonconstant shifts. Cells within 15cm of each other were connected, groups without connections were excluded. Spatial autocorrelation was assessed using 1000 permutations of shifts across fixed locations.

### Continuous-attractor simulations

We adapted the spiking continuous-attractor model of Pastoll et al. (2013); Solanka et al. (2015) using the Brian2 simulator (Stimberg et al., 2019). The implementation, parameter values, and simulation scripts are available in [mecpy](https://github.com/wulfdewolf/mecpy). Below, we describe the network and its external inputs. Values refer to the default configuration unless stated otherwise.

#### Network

The network comprised excitatory and inhibitory sheets, each containing 34 × 30 exponential integrate-and-fire neurons. Both sheets occupied a twisted torus with width 1, height 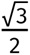, and a half-width horizontal offset across the vertical boundary. Excitatory-to-inhibitory connections had ring-shaped spatial profiles and AMPA and NMDA conductances. Inhibitory-to-excitatory connections had Gaussian spatial profiles and GABA_A_ conductances.

Additional spatially uniform inhibitory connections occurred with probability 0.4. Excitatory neurons had a spike-triggered afterhyperpolarisation conductance, and inhibitory neurons had spike-triggered adaptation. Both populations received constant background currents and independent Gaussian white noise *σ*_noise_ = 2*μV*. We integrated the dynamics with an Euler scheme at a timestep of 0.2 ms. A spatially patterned current initialised the activity bump during the first 100ms.

#### Velocity input

Each excitatory neuron had one of three preferred directions, separated by 120°. Its outgoing connectivity profile was displaced along its preferred direction. We injected a current proportional to the projection of velocity onto that direction

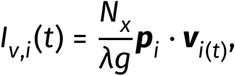

where *N_x_* is the sheet width in neurons, *λ* is the grid spacing, ***p****_i_* is the preferred-direction unit vector, and *g* is the assumed bump-speed gain per input current. The default gain was 0.6 sheet units/s/pA. Decreasing *g* therefore increased the velocity current without changing the network’s intrinsic response to current.

For shifted-velocity simulations, we first shifted position by a specified travelled distance along the recorded trajectory and then differentiated this shifted trajectory. We calculated velocity using forward differences and applied Gaussian smoothing with a 0.2s standard deviation.

#### Theta input

Both populations received a shared theta-phase signal at 8Hz. The current to neuron *i* was

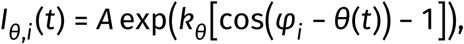

where *A* is the peak current, *φ_i_* is the neuron’s preferred phase, and *k_θ_* controls concentration. Default *A* were 375pA and 25pA for excitatory and inhibitory neurons, respectively.

#### Anchoring

An external population of independently sampled spiking cells anchored the excitatory sheet through AMPA conductances. Cell centres formed a regular lattice spanning the arena, with approximately 3.3cm spacing. We used 900 cells (30×30) for a 100×100cm arena. Connection weights followed a hexagonally periodic Gaussian template, aligning each anchoring cell’s centre with the corresponding grid phases. The default connection width was 7cm and the weight scale was 0.4nS. We defined Gaussian place features

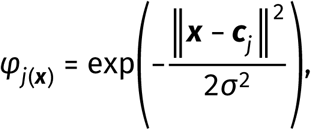

where ***c****_j_* is the field centre and *σ* = 7cm. Place cell firing rates were *r_j_*_(*t*)_ = *r*_max_*φ_j_*_(***x***_*j*(*t*)_)_, with *r*_max_ = 50Hz. Shifted place cells evaluated these features at travel-shifted positions.

#### Precession

When theta phase precession was enabled, we multiplicatively modulated each place cell’s spatial firing rate according to its preferred theta phase:

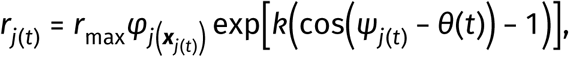

where *θ*(*t*) is the shared theta phase and *k* = 2 controls phase selectivity. The preferred phase depended on the signed distance to the field centre along the direction of travel,

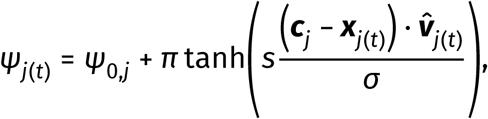

where *s* = 0.8 is the precession-slope parameter and **v̂***_j_*_(*t*)_ is the unit travel direction. For positive *s*, the preferred phase decreased as the animal traversed the field, passing through *ψ*_0,*j*_ at its centre. Centre phases were set to 0 for anchoring cells, and to *π* for grid cells, thus aligning the grid cells to the predictive part of the precession. To obtain significant predictive grid cell activity with phase-precessing anchoring inputs, we had to increase the place-field width to *σ* = 25cm and strengthen the place-to-grid connections to 1.5*nS*.

#### Successor cell anchoring

For successor cell simulations, we replaced instantaneous place features with exponentially discounted averages along the unshifted recorded trajectory. Writing *φ_t_*_,*j*_ = *φ_j_*_(***x***(*t*))_, we computed, for a positive temporal horizon ℎ*_j_*,

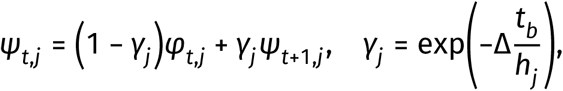

where Δ*t_b_* = 60ms was the behavioural sampling interval. The recursion was evaluated backwards, with *ψ_T_*_,*j*_ = *φ_T_*_,*j*_, equivalent to holding the final feature constant beyond the recording.

Negative horizons used the same procedure on the reversed trajectory, yielding discounted past features; zero horizons retained instantaneous place features.

## Acknowledgements

We want to thank Angus Chadwick, Harry Clark, Ian Hawes, and Nina Kudryashova for their feedback on early versions of the manuscript. We thank the Cacucci, Giocomo, Krupic, Moser, and Wills labs for collecting and publicly sharing the datasets analysed in this study. WDW was supported by the United Kingdom Research and Innovation Engineering and Physical Sciences Research Council (UKRI EPSRC, grant EP/S02431X/1) Centre for Doctoral Training in Biomedical AI at the University of Edinburgh, School of Informatics. CH was supported by the UKRI Biotechnology and Biological Sciences Research Council (BBSRC, grant BB/X01861X/1). This work made use of the resources provided by the Edinburgh Compute and Data Facility ([ECDF](http://www.ecdf.ed.ac.uk/)).

## Supplemental material

**Supplemental Figure 1:**
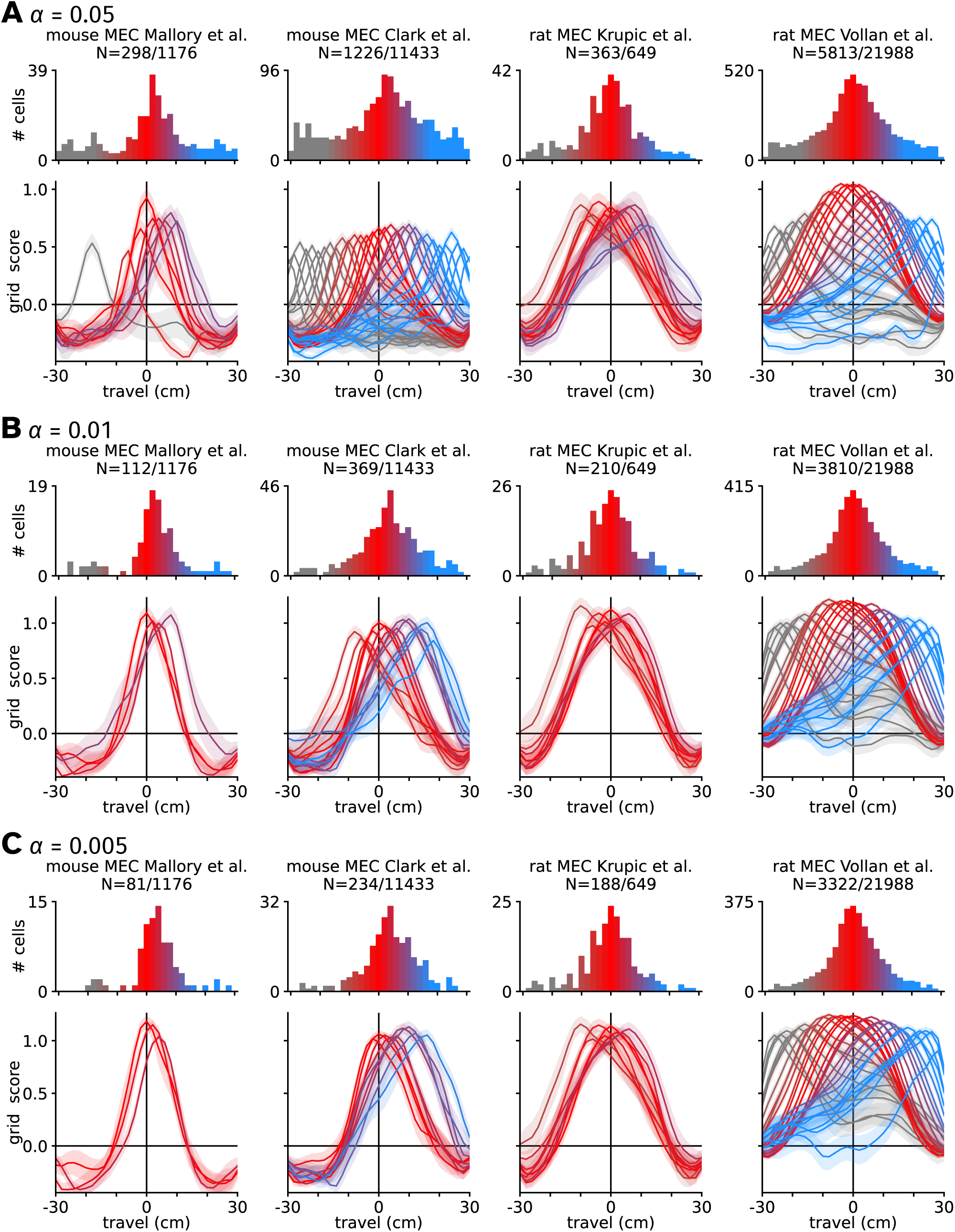
Grid score at travel shifts and varying significance levels. For 4 datasets with MEC grid cells, classified using grid score; top row: number of cells per preferred travel shift, colour-coded from past (gray), to current (red), to future (blue); bottom row: grid score across travel shifts, grouped by preferred travel shift. Line indicates mean, shade indicates standard error. Curves are only shown for groups with at least 4 cells. From (A) to (C) for significance levels *α* = 0.05 (default for the grid GLMS), *α* = 0.01, and *α* = 0.005.

**Supplemental Figure 2:**
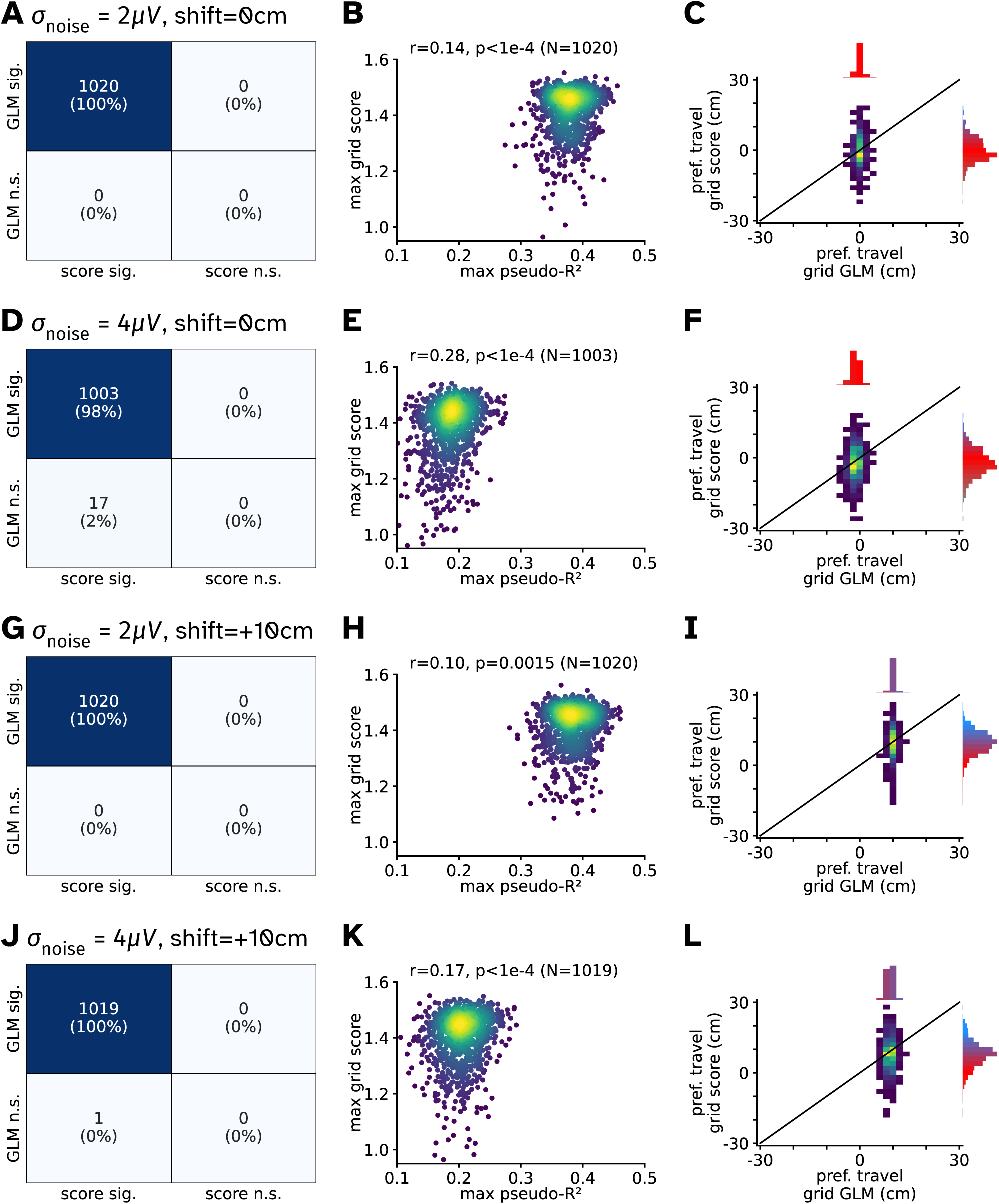
Comparison of grid score versus grid GLMs for simulations at different noise levels and shifts. **(A-C)** For a simulation with the default noise level of 2*μV*; **(A)** Confusion matrix comparing classified grid cells using GLM versus grid score. **(B)** Grid score versus pseudo-R^2^ at preferred travel shift for overlapping cells classified using GLM versus grid score. **(C)** Preferred travel shift found using GLM versus grid score. **(D-F)** Same as (A-C) but for a higher noise level (4*μV*). **(G-I)** Same as (A-C) but with an induced velocity and place cell shift of +10cm. **(J-L)** Same as (D-F) but with an induced velocity and place cell shift of +10cm.

**Supplemental Figure 3:**
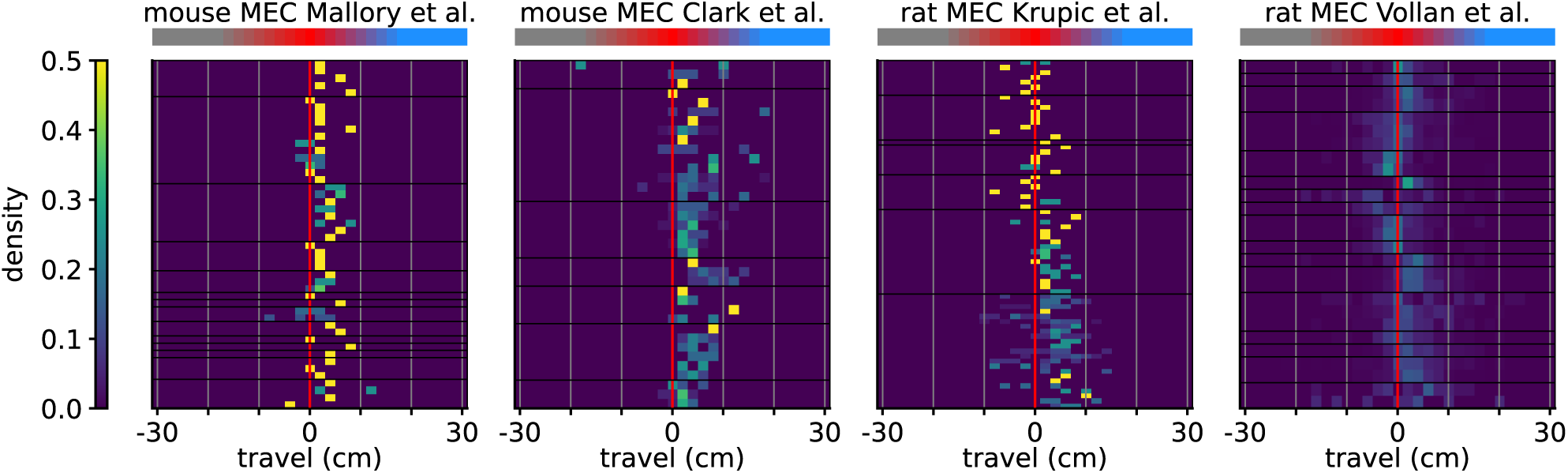
Grid cell preferred travel shift distributions per animal and session. Colour indicates density, blocks indicate animals, and every row is a session. All classified using grid cell GLMs.

**Supplemental Figure 4:**
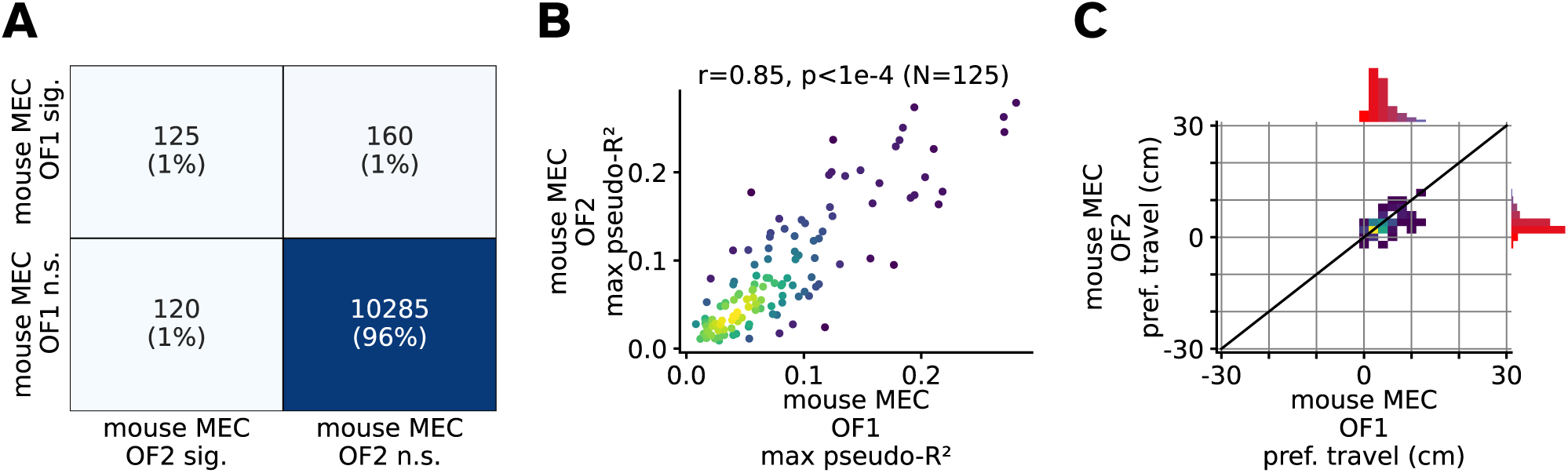
Comparison of grid GLMs across foraging session in the same environment. **(A)** Confusion matrix comparing classified grid cells from mouse MEC in the first Clark et al. foraging session (OF1) versus the second session (OF2). **(B)** Pseudo-R^2^ at preferred travel shift for overlapping cells. **(C)** Preferred travel shift for overlapping cells..

**Supplemental Figure 5:**
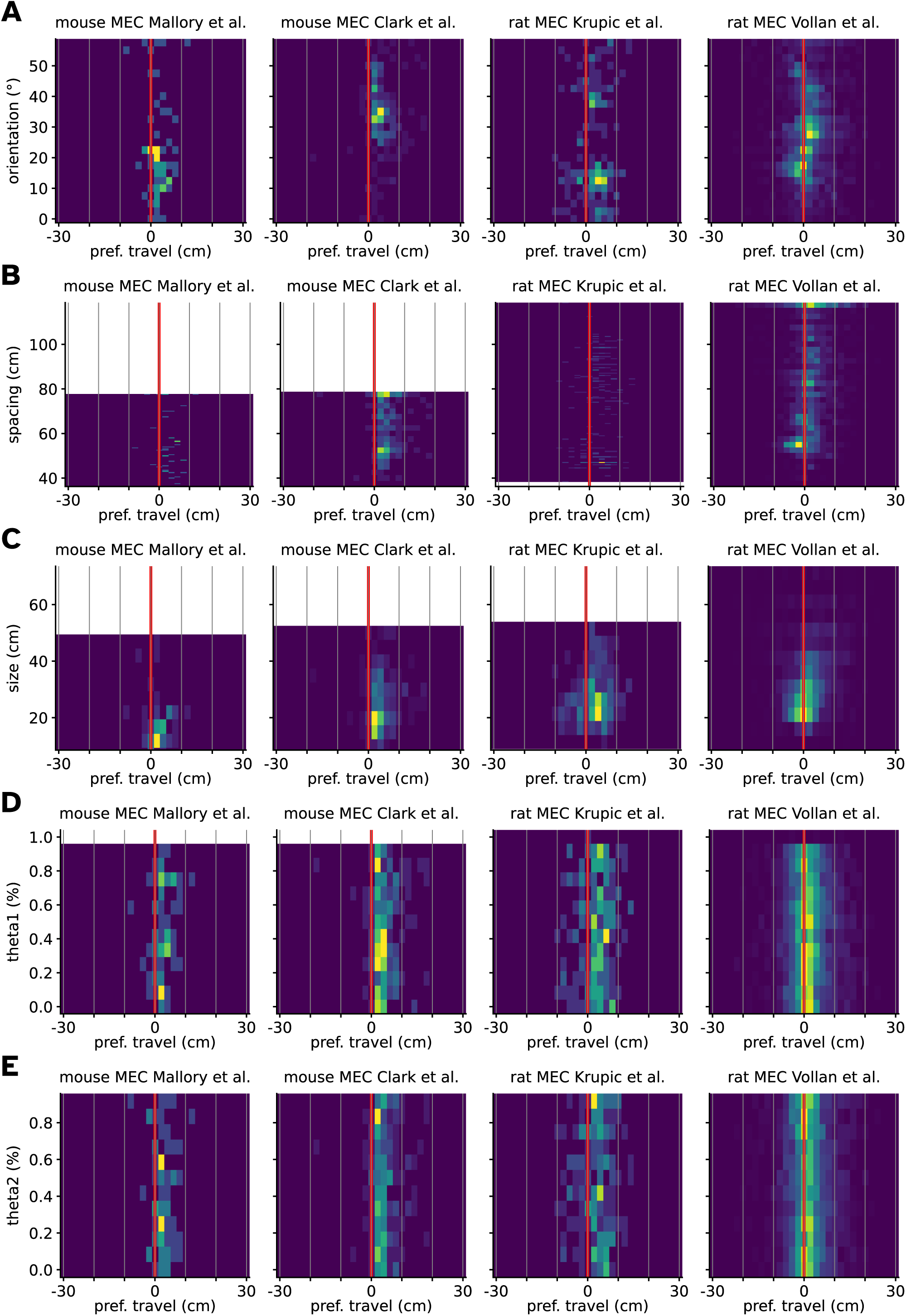
Preferred travel shift versus grid parameters. Preferred travel shift versus grid orientation *θ* in **(A)**, field spacing *l* in **(B)**, field size 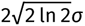 (full width at half maximum of the Gaussian) in **(C)**, and phase coordinates *φ*_1_ and *φ*_2_ in **(D)** and **(E)**, respectively.

**Supplemental Figure 6:**
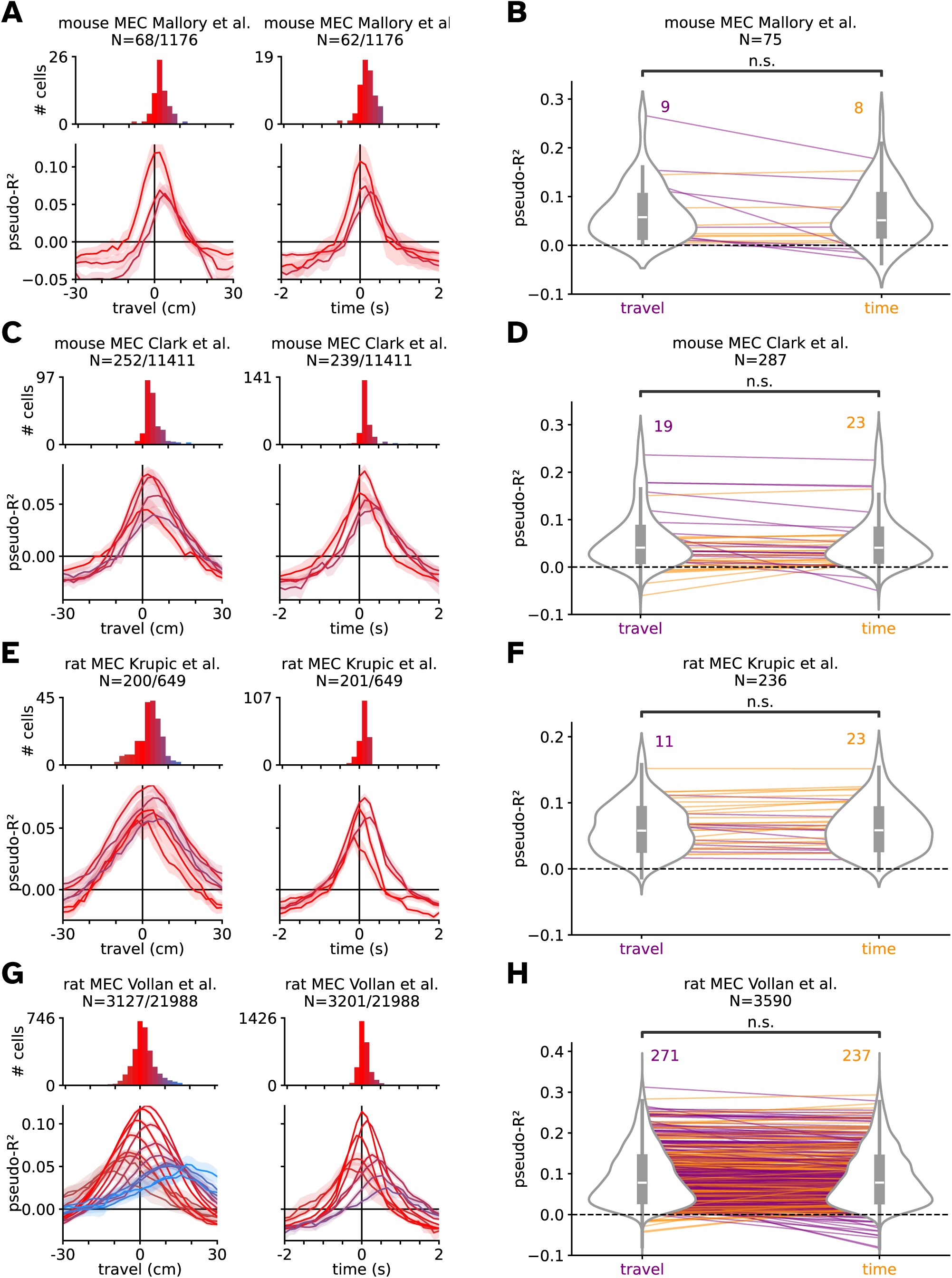
Travel versus time shifts. Left column: for 4 datasets with MEC grid cells, classified using grid cell GLMs; top row: number of cells per preferred travel shift, colour-coded from past (gray), to current (red), to future (blue); bottom row: pseudo-R^2^ across travel shifts, grouped by preferred travel shift. Right column: pseudo-R^2^ for grid cell GLMs fit using travel (purple) vs. time (orange) projections. Coloured lines indicate cells whose performance is significantly higher in one projection (paired onse-sided Wilcoxon signed-rank test). Populations were tested using a linear mixed-effects model of score differences, with animal-specific random intercept (two-sided Wald test of the fixed intercept).

**Supplemental Figure 7:**
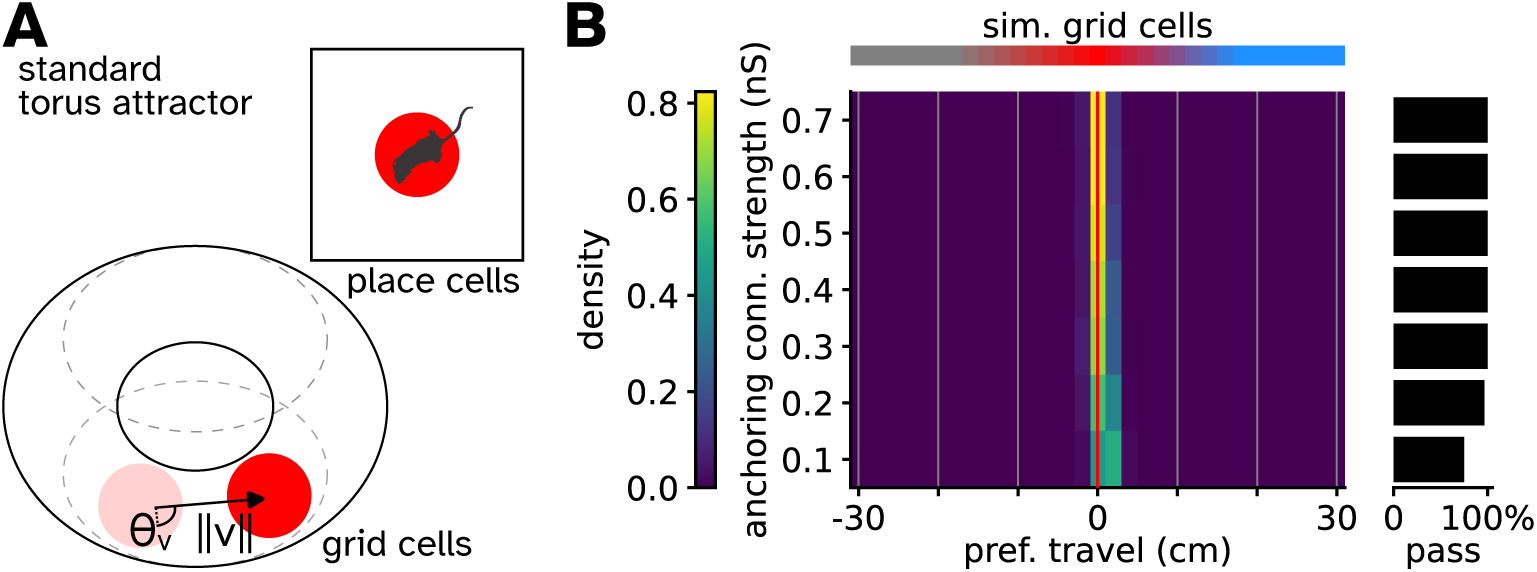
A standard grid cell attractor model is not predictive. **(A)** A torus attractor of grid cells moves through velocity inputs animal with anchoring inputs from anchoring place cells. **(B)** Density of preferred travel shifts versus place-to-grid connection strength. Top: past-current-future color mapping. Right: percentage of cells that pass the grid GLM criterium.

**Supplemental Figure 8:**
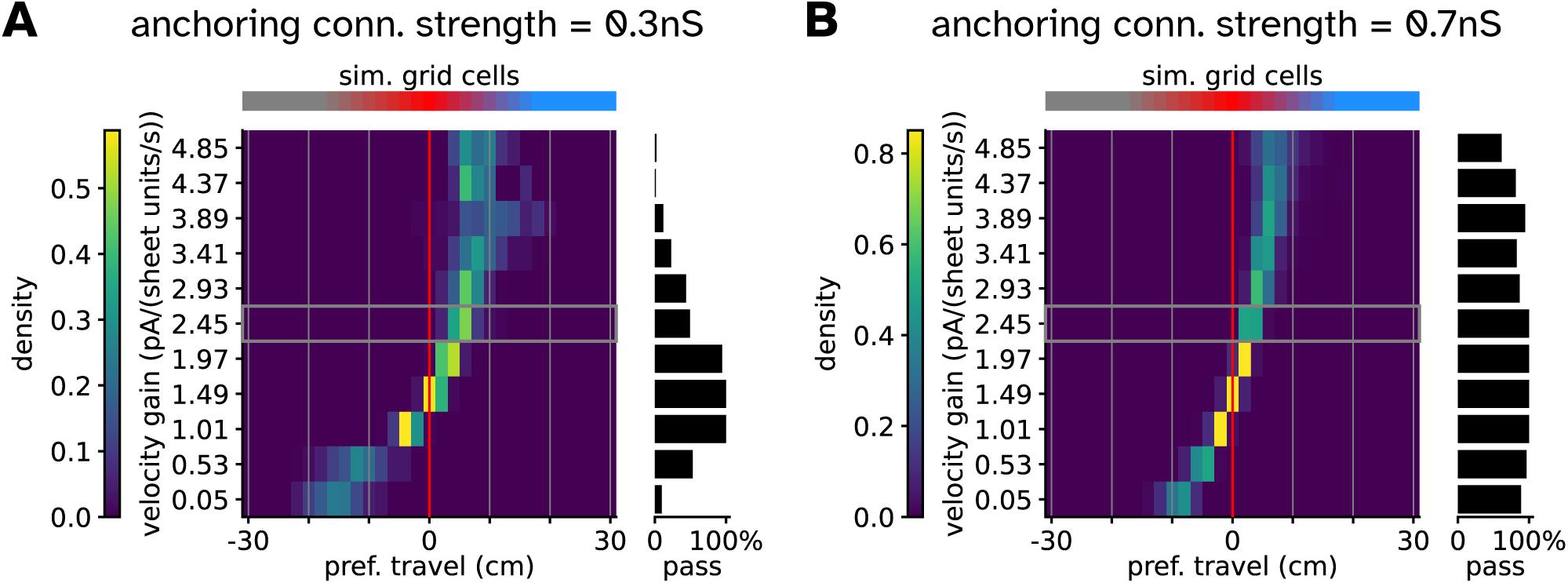
Varying velocity gain at different anchoring strengths. Density of preferred travel shifts of simulated grid cells versus velocity gain. Top: past-current-future colour mapping. Right: percentage of cells that pass the grid GLM criterium. In (A) for low anchoring strength, in (B) for high anchoring strength.

**Supplemental Figure 9:**
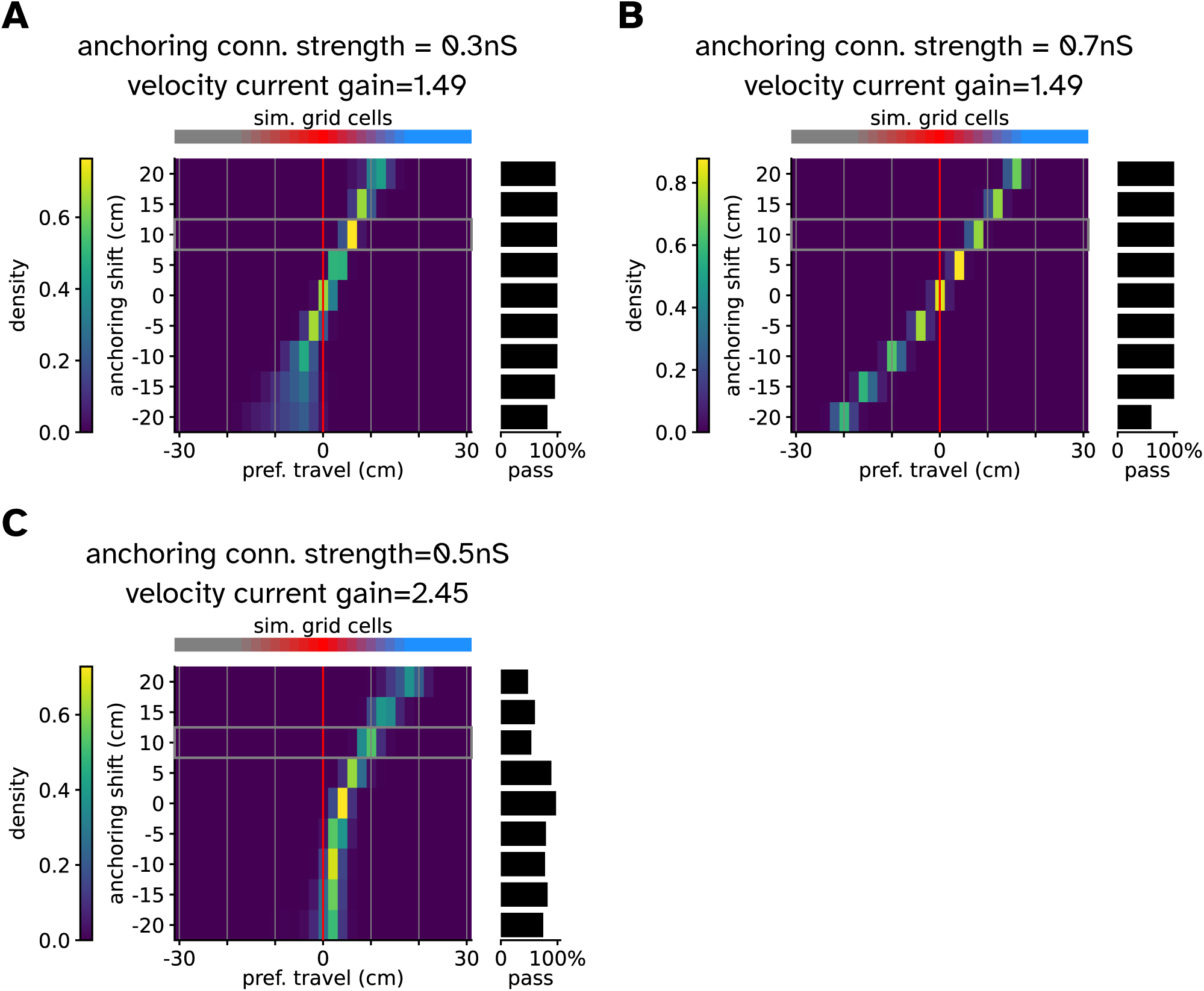
Varying anchoring shift at different anchoring strengths. Density of preferred travel shifts of simulated grid cells versus imposed anchoring shift. Top: past-current-future colour mapping. Right: percentage of cells that pass the grid GLM criterium. In (A) for low anchoring strength, in (B) for high anchoring strength, in (C) for standard anchoring strength but with increased velocity gain.

**Supplemental Figure 10:**
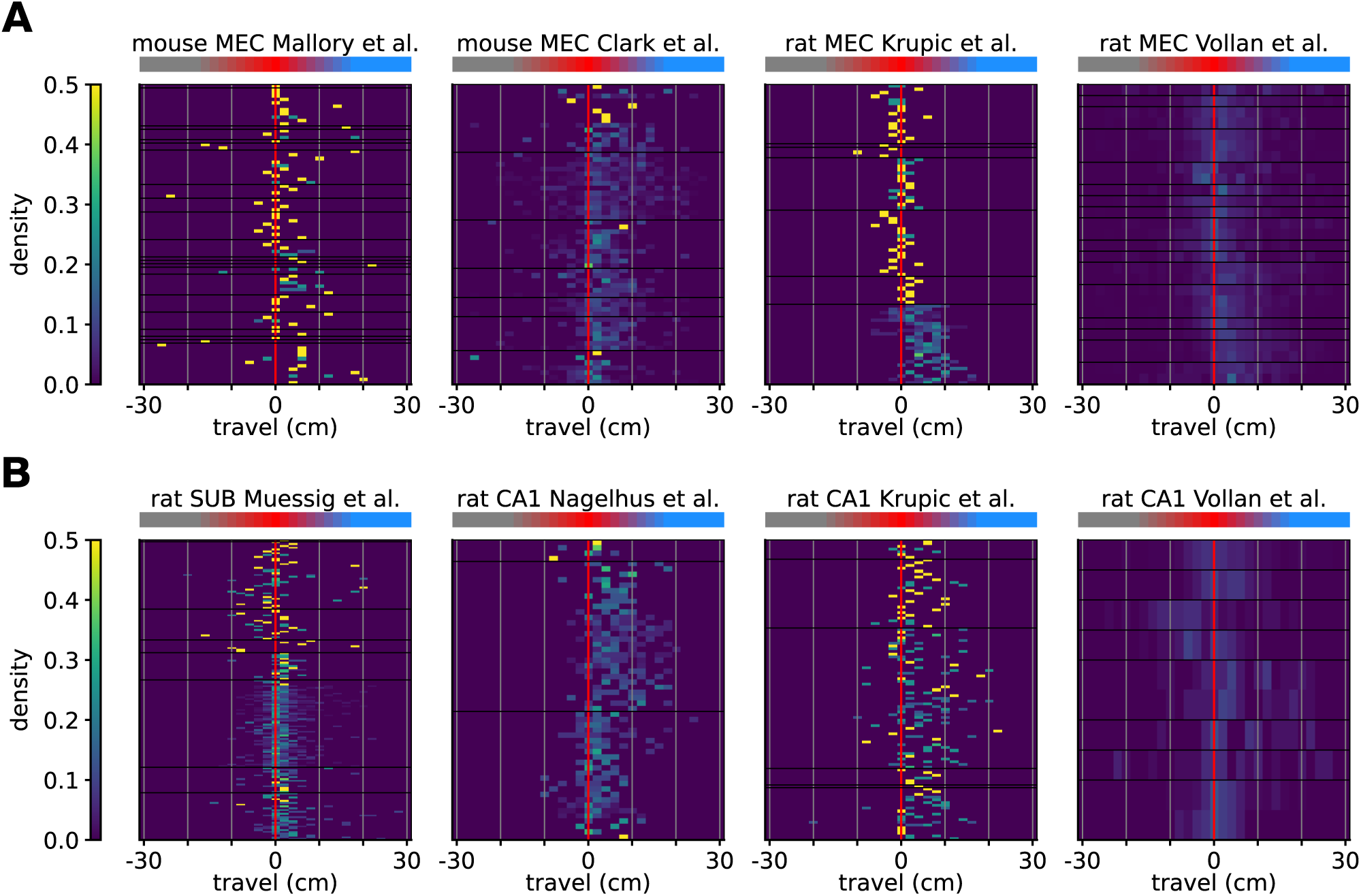
Non-grid spatial cell travel shift distributions per animal and session. Colour indicates density, blocks indicate animals, and every row is a session. All classified using spatial GLMs, with grid cells excluded. In (**A**) for MEC non-grid spatial cells, in **(B)** for SUB or CA1 non-grid spatial cells.

**Supplemental Figure 11:**
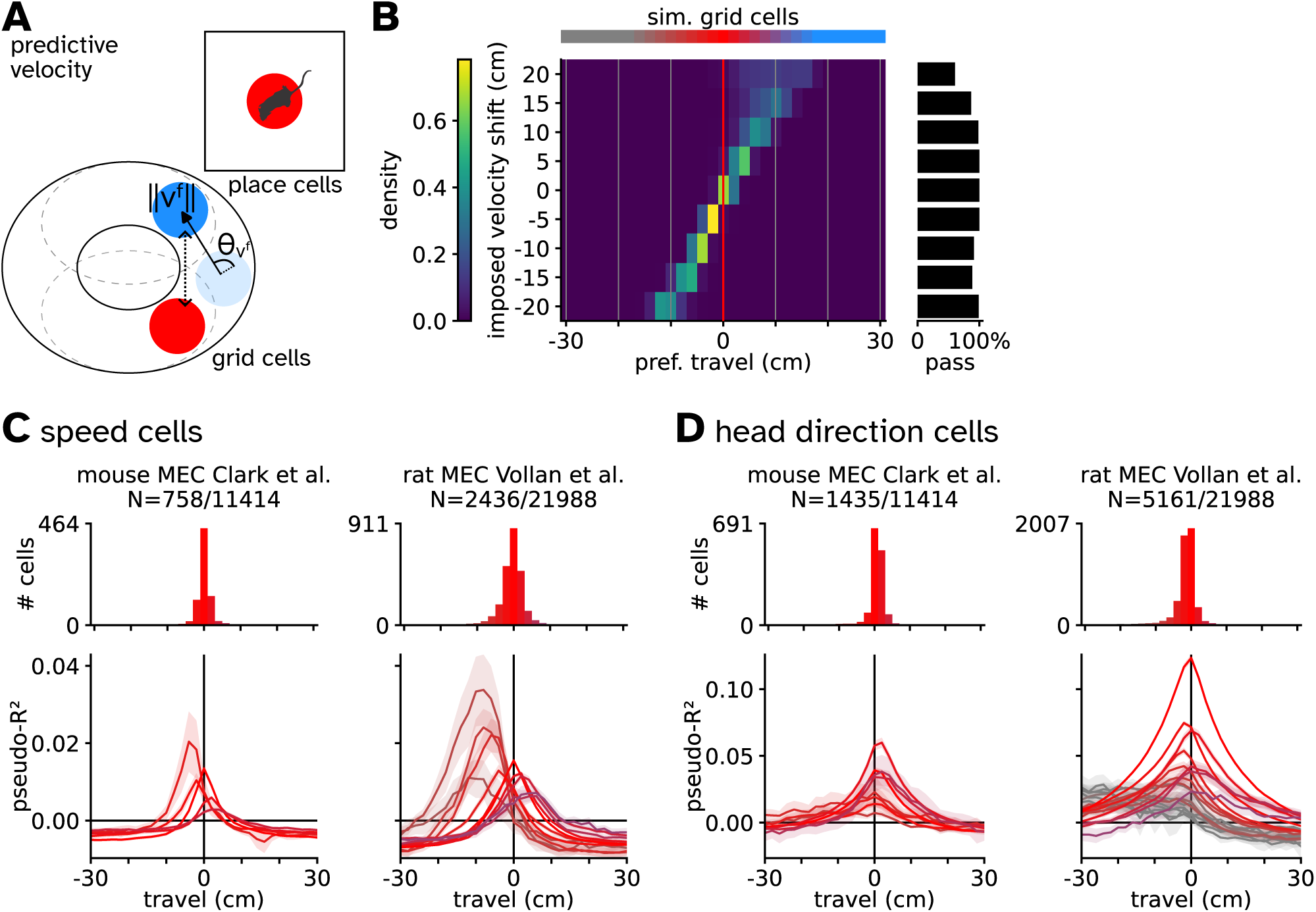
Future velocity makes the grid attractor operate in future space, but is not available in MEC. **(A)** We feed future velocity into the attractor model while keeping anchoring inputs unshifted. **(B)** Density of preferred travel shifts of simulated grid cells versus imposed velocity shift. Top: past-current-future colour mapping. Right: percentage of cells that pass the grid GLM criterium. **(C)** For 2 MEC datasets, classified using running speed GLMs; top row: number of cells per preferred travel shift, colour-coded from past (gray), to current (red), to future (blue); bottom row: pseudo-R^2^ across travel shifts, grouped by preferred travel shift. Line indicates mean, shade indicates standard error. **(D)** Same as (D) but classified using head direction GLMs.

**Supplemental Figure 12:**
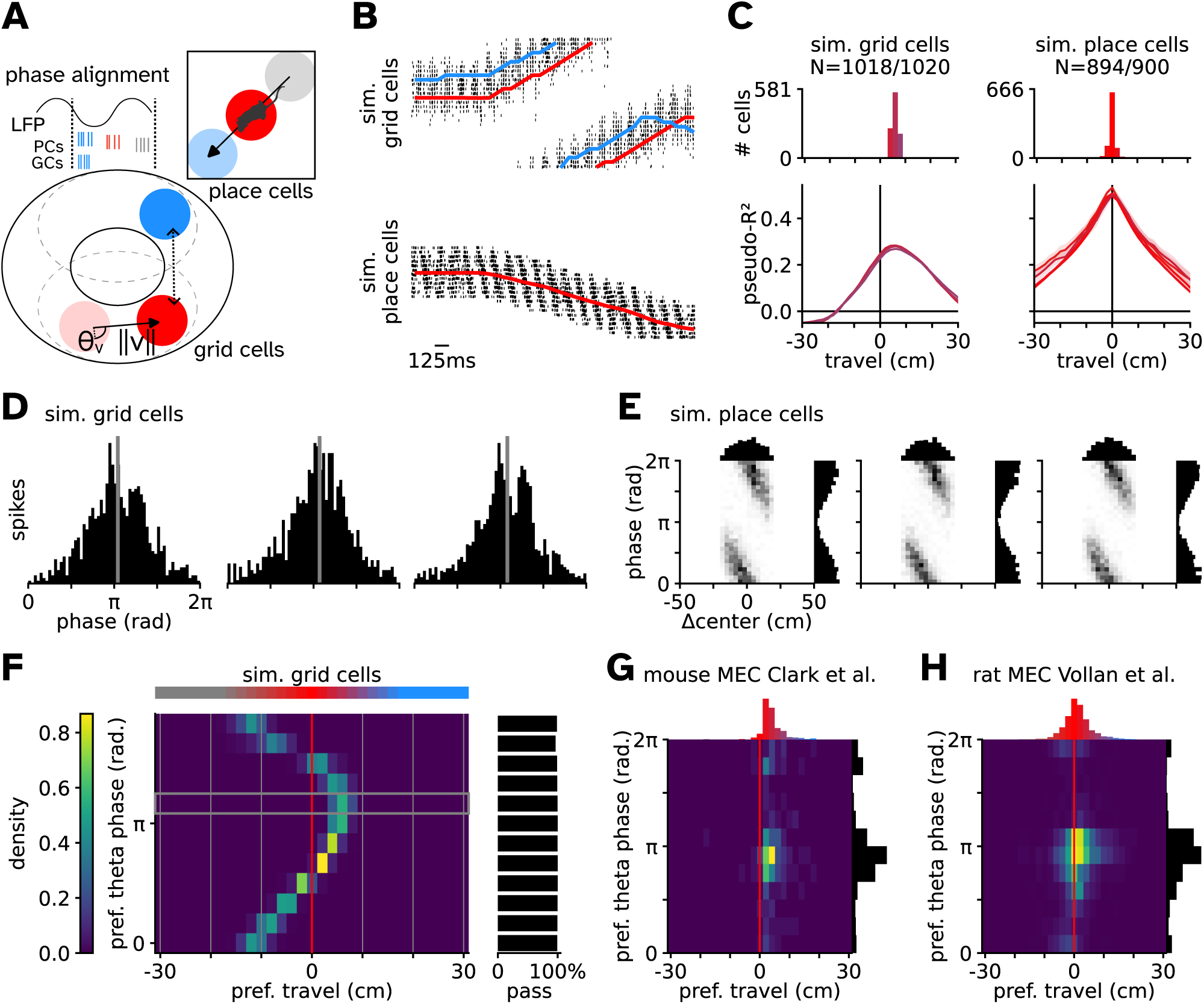
Theta gating precessing place cell input pulls the grid attractor towards future locations. **(A)** We align the preferred theta phase of the grid attractor to the predictive phase of a precessing place cell population, effectively gating the anchoring information to future locations. **(B)** Spike raster for a segment of 2 seconds of simulated data. The red line indicates the cell whose firing field centre is closest to the current position, the blue line indicates the same but for position 10cm in the future. **(C)** Preferred travel shifts for an example model 2 simulation. Top row: number of cells per preferred travel shift, colour-coded from past (gray), to current (red), to future (blue). Bottom row: pseudo-R^2^ across travel shifts, grouped by preferred travel shift. Line indicates mean, shade indicates standard error. Left column: for simulated grid cells, fitted with a grid cell GLM. Right column: for simulated place cells, using a spatial GLM. **(D)** Spike count by theta phase for 3 example simulated grid cells. **(E)** Spike count for theta phase versus distance to place field centre for 3 example simulated precessing place cells. Darker colour indicates a higher count. **(F)** Preferred travel shift versus preferred theta phase for simulated grid cells. Each row corresponds to an independent simulation. The highlighted row is the simulation in (C). **(G)** Preferred travel shift versus preferred theta phase for grid cells recorded from mice. Pooled across all animals. **(H)** Same as (G) but for rats.

